# Gut Commensal Pathobionts Determine Colitis Response to Dietary Arginine

**DOI:** 10.64898/2026.11.30.769182

**Authors:** Chi Yan, Wenxuan Dong, Bethany Korwin-Mihavics, Gillian Hughes, Kate Stack, Kevin J. Schwartz, Zhou Jason Shi, Parijat Bandyopadhyay, Suzanne Devkota, Vanessa Sperandio, Margaret Alexander

## Abstract

The role of dietary arginine (Arg) in inflammatory bowel disease (IBD) remains controversial, where studies have yielded contradictory results, with elevated Arg reported to both worsen and ameliorate disease. The precise mechanism underlying these conflicting findings remains unclear. Here, we demonstrate that the disease implications of dietary Arg are dictated by both the metabolic capacity of gut microbes and the downstream immune consequences they provoke. We isolated a previously uncultivated commensal pathobiont, *Clostridium muricolitidis*, which alone can worsen colitis. *C. muricolitidis* harbors the Arg catabolism gene *speA* (encoding Arg decarboxylase), and exogenous Arg enhances its oxidative stress resistance and contributes to its expansion during colitis. Upon inflammation-induced barrier disruption, *C. muricolitidis* translocates into the damaged mucosa and drives colitis severity in a macrophage-dependent manner. Mechanistically, phagocytosis of *C. muricolitidis* stimulates NF-κB signaling to promote thrombospondin-1 (Thbs1) expression, which subsequently activates latent TGF-β and ultimately impairs epithelial regeneration. In humans, Arg-metabolizing pathobionts are distributed across individuals; yet, overall enriched in IBD patients. Together, our findings reveal that the impact of dietary Arg hinges on the interplay between microbial metabolic capacity and host immune responses, laying the groundwork for future microbiota-informed precision nutrition in IBD, in which gut microbiota metabolic profiles and the immune modulatory potential of these microbes may help identify patients most likely to benefit from dietary Arg interventions.

**In Brief:** The impact of dietary arginine (Arg) on colitis is context-dependent and dictated primarily by the gut microbiota. A previously uncultivated commensal pathobiont, *Clostridium muricolitidis* (*C. muricolitidis*), expands during colitis and induces myeloid-derived thrombospondin-1 (Thbs1), driving worsened colitis in response to elevated Arg.

**Highlights:**

- Dietary Arg exerts divergent effects on colitis depending on the gut microbiota
- Arg enhances pathobiont *C. muricolitidis* oxidative stress resistance and expansion during inflammation
- Pathobiont-induced myeloid Thbs1 impairs epithelial repair and exacerbates colitis
- Arg-metabolizing human gut pathobionts are associated with human IBD

## Introduction

As the global prevalence of inflammatory bowel disease (IBD), mainly Crohn’s disease (CD) and ulcerative colitis (UC), continues to rise ^1^, its high heterogeneity poses a major challenge to developing effective therapeutic strategies ^2^. Dietary modulation of intestinal inflammation long predates targeted pharmacotherapies for IBD ^3^, remaining both a recommended clinical adjunct and a patient-initiated strategy ^4–6^. Driven by evolving insights into IBD pathogenesis and immunological heterogeneity, there is growing emphasis on tailoring dietary interventions to improve disease outcomes ^7–8^. Arginine (Arg) has emerged as a promising candidate, owing to its role in orchestrating immune cell responses ^9–10^ and restoring epithelial barrier under inflammatory stress ^11^. Likewise, early studies demonstrated that Arg supplementation mitigates murine colitis with significant reduction in proinflammatory cytokines ^12–14^; yet, emerging evidence reveals striking contradictions, showing that supplemental Arg confers negligible protection or even aggravates mucosal inflammation ^15–16^. These disparate findings indicate that Arg is not a universally effective intervention, but rather a context-dependent strategy. However, given the multifaceted nature of Arg metabolism, disentangling how it contributes to divergent intestinal outcomes remains a critical challenge.

Distinct intestinal microbiota can modulate colitis severity via various effector mechanisms emphasizing the importance of personalized treatment according to unique microbial signatures ^17^. Dietary components can also directly interact with the microbiome, which is increasingly recognized as a key determinant of dietary intervention efficacy ^18–19^. For example, the *Bacteroides* gene *bo-ansB* alters the effect of asparagine supplementation on colorectal cancer progression by reducing intestinal asparagine levels and impairing CD8^+^ T cell function ^20^. Arg supplementation supports the growth of specific bacteria and modulates the gut microbial composition ^14, 21^, raising the possibility that the microbiota actively dictates host responses to Arg. Despite these insights into amino acid–microbiome interactions, the crosstalk between dietary Arg and the gut microbiota remains largely unexplored. Specifically, whether its impact on intestinal inflammation is microbiota-dependent and how baseline microbial profiles or specific Arg-responsive taxa dictate these outcomes remains unknown.

In this study, we discovered that the impact of exogenous Arg on colitis is dependent primarily on the baseline gut microbiota and the presence of specific commensal pathobionts rather than direct host response. Under inflammatory conditions, Arg enhances bacterial oxidative stress resistance and fuels the expansion of *Clostridium muricolitidis*, a pathobiont encoding the Arg decarboxylase gene *speA*. The amassed *C. muricolitidis* translocates across damaged mucosa and induces the expression of monocyte/macrophage-derived thrombospondin-1 (Thbs1), which activates latent TGF-β and impairs epithelial regeneration contributing to exacerbated colitis. By reconciling the long-standing discrepancies regarding dietary Arg supplementation in IBD, our findings demonstrate how host microenvironmental cues dictate gut bacterial expansion based on their metabolic capacity and downstream disease outcomes, providing fundamental insights into host-microbe interactions in colitis pathogenesis. Finally, we report that select Arg-metabolizing pathobionts are enriched in human IBD, highlighting their potential role in disease progression and representing potential therapeutic targets.

## Results

### Exogenous Arg exacerbates colitis in a sex- and vendor-specific manner

To investigate the impact of exogenous Arg on intestinal inflammation, we orally administered Arg to specific pathogen-free (SPF) male C57BL/6J mice (Jackson Laboratory) maintained on Inotiv 2916 chow and induced acute colitis with DSS as shown in Figure 1A. Contrary to the protective effects previously reported in this model ^12–13^, Arg-treated mice exhibited significantly exacerbated weight loss, colon shortening, and mucosal damage compared to controls (Figures 1A-D). Given that macronutrient composition can profoundly shape the outcomes of nutritional interventions ^22^, we reasoned that this discrepancy might be due to differences in the baseline diet. However, repeating the experiments using an alternative diet (Inotiv 2919) with altered protein and fat ratios also showed Arg-induced aggravation of colitis (Figures S1A-S1D). Furthermore, to control for potential side effects from transient high-concentration doses via oral gavage ^23^, we provided Arg *ad libitum* in the drinking water. Continuous Arg administration similarly exacerbated disease severity (Figures S1E and S1F), revealing the detrimental effect of dietary Arg in colitis was independent of basal diet composition or delivery method.

**Figure 1.**
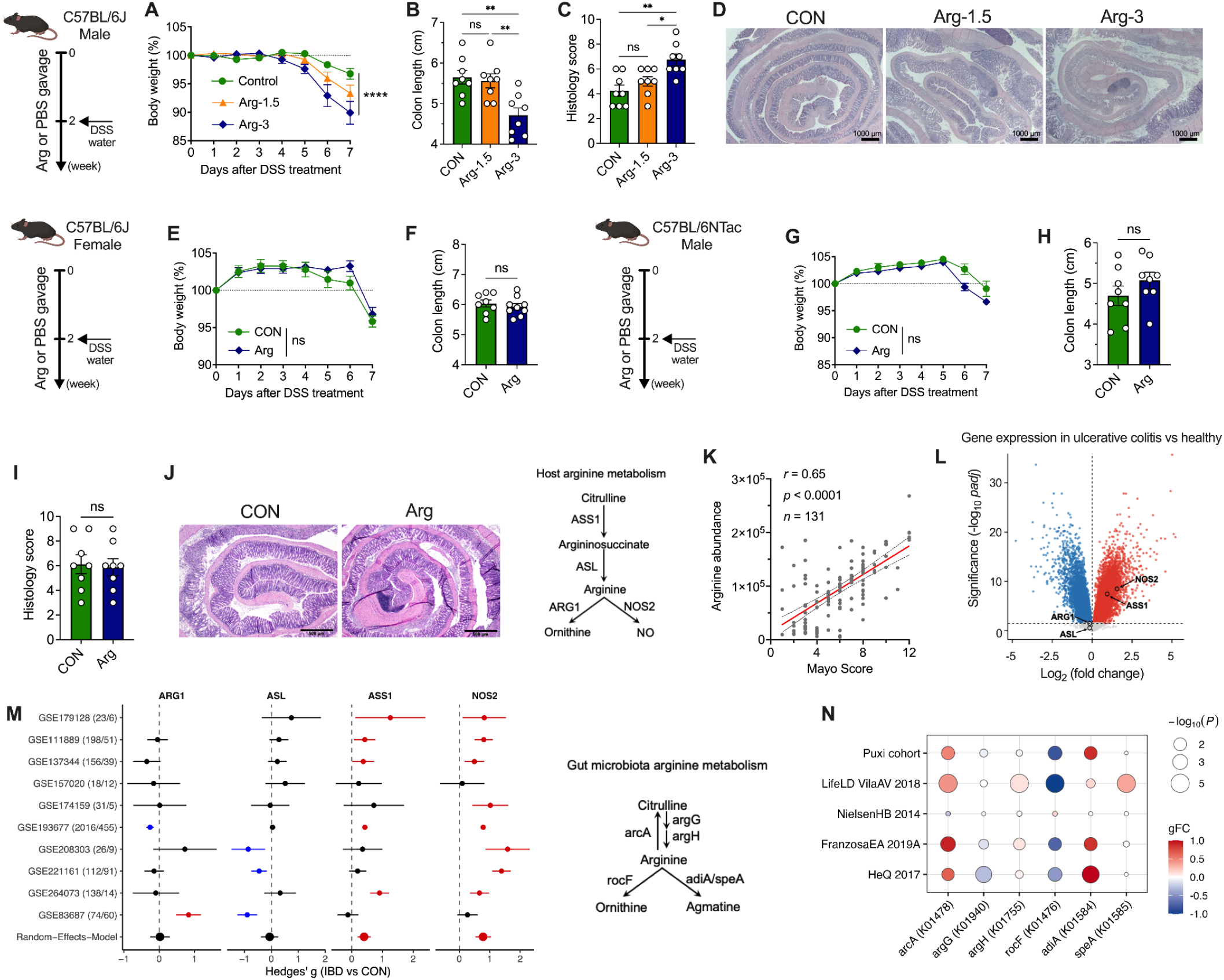
Dietary Arg exacerbates colitis in a sex- and vendor-specific manner. (A-D) SPF C57BL/6J (Jackson) male mice were gavaged daily with Arg at 1.5 mg/g (Arg-1.5) or 3 mg/g (Arg-3) body weight or with PBS (control) for 3 weeks; 2% DSS was given in the drinking water from week 2 for 7 days (n = 8/group). (A) Body weight percentage changes. (B) Day 7 colon lengths. (C and D) Colonic histological scores and representative H&E images (scale bar, 1000 μm). (E and F) SPF C57BL/6J (Jackson) female mice were treated with 3 mg/g Arg or PBS (n = 8-9/group). (E) Body weight percentage changes. (F) Day 7 colon lengths. (G-J) SPF C57BL/6NTac (Taconic) male mice were treated with 3 mg/g Arg or PBS (n = 8/group). (G) Body weight percentage changes. (H) Day 7 colon lengths. (I and J) Colonic histological scores and representative H&E images (scale bar, 500 μm). (K) Spearman correlation between serum Arg abundance and Mayo score in patients with UC (n = 131). Data were reanalyzed from the source data of Liu et al. ^15^ (L) Volcano plot of colonic gene expression in UC patients (n = 87) versus healthy subjects (n = 21) (GSE92415). (M) Meta-analysis of 10 independent studies of Arg metabolism gene expression in colon tissue from patients with IBD versus non-IBD controls using a random-effects model, blue indicates decreased in IBD, red indicates increased. (N) Cross-cohort reanalysis of gut microbial Arg metabolism genes in IBD versus healthy controls. Generalized fold changes (gFC) and FDR-adjusted p values for the indicated KEGG orthology genes were extracted from the source data of Ning et al. ^25^ and re-plotted. (A-C) and (E-I) results are shown as mean ± SEM; each point represents an individual mouse. Correlation in (K) is Spearman rho with *p* values listed. Statistical analyses: two-way ANOVA with Sidak test (A, E, and G), one-way ANOVA with Tukey (B and C), unpaired Welch’s t-tests (F, H, and I). \*\*\*\**p* < 0.0001, \*\*\**p* < 0.001, \*\**p* < 0.01, \**p* < 0.05; ns, not significant. See also Figures S1-S2.

We next examined whether this pathogenic effect was dependent on mouse sex. Unexpectedly, Arg supplementation failed to aggravate DSS-induced colitis in female C57BL/6J mice (Figures 1E and 1F). To further verify whether this Arg-aggravated and sex-restricted disease phenotype extended to non-chemically induced intestinal inflammation, we used *Il10^⁻/⁻^* mice (Jackson Laboratory) as a spontaneous colitis model. Arg-supplemented male *Il10^⁻/⁻^* mice exhibited lower body weight, significantly elevated fecal lipocalin-2 levels, and a trend toward colon shortening, whereas female *Il10^⁻/⁻^* mice were completely resistant to these pathophysiological changes (Figures S2). Since host genetics could not explain these phenotypic differences, we hypothesized that baseline gut microbiota composition might be the driving factor. To assess whether this was a sex- or microbiota-dependent difference, we administered Arg to male C57BL/6NTac mice from Taconic, which share the C57BL/6 inbred lineage with our Jackson cohort and received the same diet and dosing regimen, but harbor a well-documented distinct vendor-associated microbiota ^24^. Strikingly, Arg supplementation had no impact on weight loss, colon length, or histological damage in Taconic males subjected to DSS (Figures 1G-1J), suggesting that baseline microbiota composition contributes to the pathological impact of Arg on colitis.

As our initial findings that exogenous delivery of Arg worsened colitis was in contrast to previous reports ^12–13^, we assessed Arg metabolism in human IBD patients to evaluate whether host Arg metabolism dysregulation correlates with disease severity in human IBD. Reanalysis of a published ulcerative colitis (UC) cohort ^15^ revealed a positive correlation between circulating Arg abundance and disease severity (Figure 1K). Mucosal transcriptomic profiling from UC patients and healthy controls demonstrated significant enrichment of the Arg biosynthetic enzyme *ASS1* (argininosuccinate synthase 1) and the Arg-consuming enzyme *NOS2* (inducible nitric oxide synthase) (Figure 1L). Furthermore, a random-effects meta-analysis across ten independent cohorts confirmed the uniform upregulation of *ASS1* and *NOS2*, whereas *ARG1* (arginase 1) and *ASL* (argininosuccinate lyase) showed no consistent alterations (Figure 1M). These clinical findings imply that host Arg metabolism is markedly perturbed during IBD, favoring a state of concurrent hyper-synthesis and consumption. This host-level metabolic overdrive aligns with recent clinical observations identifying altered Arg dynamics as a signature diagnostic hallmark for IBD ^25^, as well as preclinical studies demonstrating that elevated dietary Arg and *ASS1* overexpression exacerbates colitis in murine models ^15^. However, the role of the microbiota and microbial Arg catabolism in the context of intestinal inflammation had not been investigated. Reanalysis of metagenomic data across independent IBD cohorts ^25^ revealed that bacterial Arg biosynthetic genes (*argG* and *argH*) were largely unchanged in IBD vs. non-IBD subjects, whereas genes encoding Arg-consuming enzymes, including Arg deiminase (*arcA*) and Arg decarboxylase (*adiA* and *speA*), were significantly enriched in IBD patients (Figure 1N). These results indicate that host Arg dysregulation may shape the gut microbial metabolic landscape in IBD, driving changes specifically enriched in Arg consumption pathways.

Taken together, these findings demonstrate that exogenous Arg exerts sex- and vendor-dependent inflammatory outcomes, where the baseline gut microbiota may serve as a critical determinant.

### Microbiota-mediated CD4^+^ T cell modulation by dietary Arg is dispensable for colitis exacerbation

Given evidence that Arg availability can regulate CD4⁺ T cell response and CD4⁺ T cells impact IBD pathogenesis ^9, 26^, we next examined whether CD4⁺ T cells contribute to the Arg-induced colitis exacerbation in our model. Arg supplementation increased ileal lamina propria Th17 (CD4⁺ Rorγt⁺, CD4⁺ IL-17a⁺) and Treg (CD4⁺ Foxp3⁺) cells in a dose-dependent manner, as assessed via flow cytometry (Figures 2A and 2B; Figure S3A). Notably, this immune remodeling was localized to the ileum, where T cell populations in the spleen and colon were not altered in response to Arg (Figures S3B and S3C). Conversely, Arg supplementation did not affect ileal CD4⁺ Rorγt⁺ and CD4⁺ IL-17a⁺ cells in Taconic mice, where these populations instead trended lower (Figures 2C and 2D; Figure S3D). Given that the differences in Jackson vs. Taconic immune responses mirrored the cohort-specific colitis severity, and small intestinal Th17 levels are regulated by the microbiota ^24, 27^, we next tested whether the gut microbiota was required for the immune effects of Arg supplementation. Antibiotic cocktail (ABX) treatment completely abolished the Arg-induced elevation of ileal Th17 cells (CD4⁺ Rorγt⁺ and CD4⁺ IL-17a⁺) in Jackson mice (Figure 2E; Figure S4A). Arg supplementation had no direct effect on IL-17a production in Th17 skewed splenic CD4⁺ T cells in *vitro* (Figure S4B), suggesting that dietary Arg modulates ileal CD4⁺ T cells in a microbiota-dependent manner.

**Figure 2.**
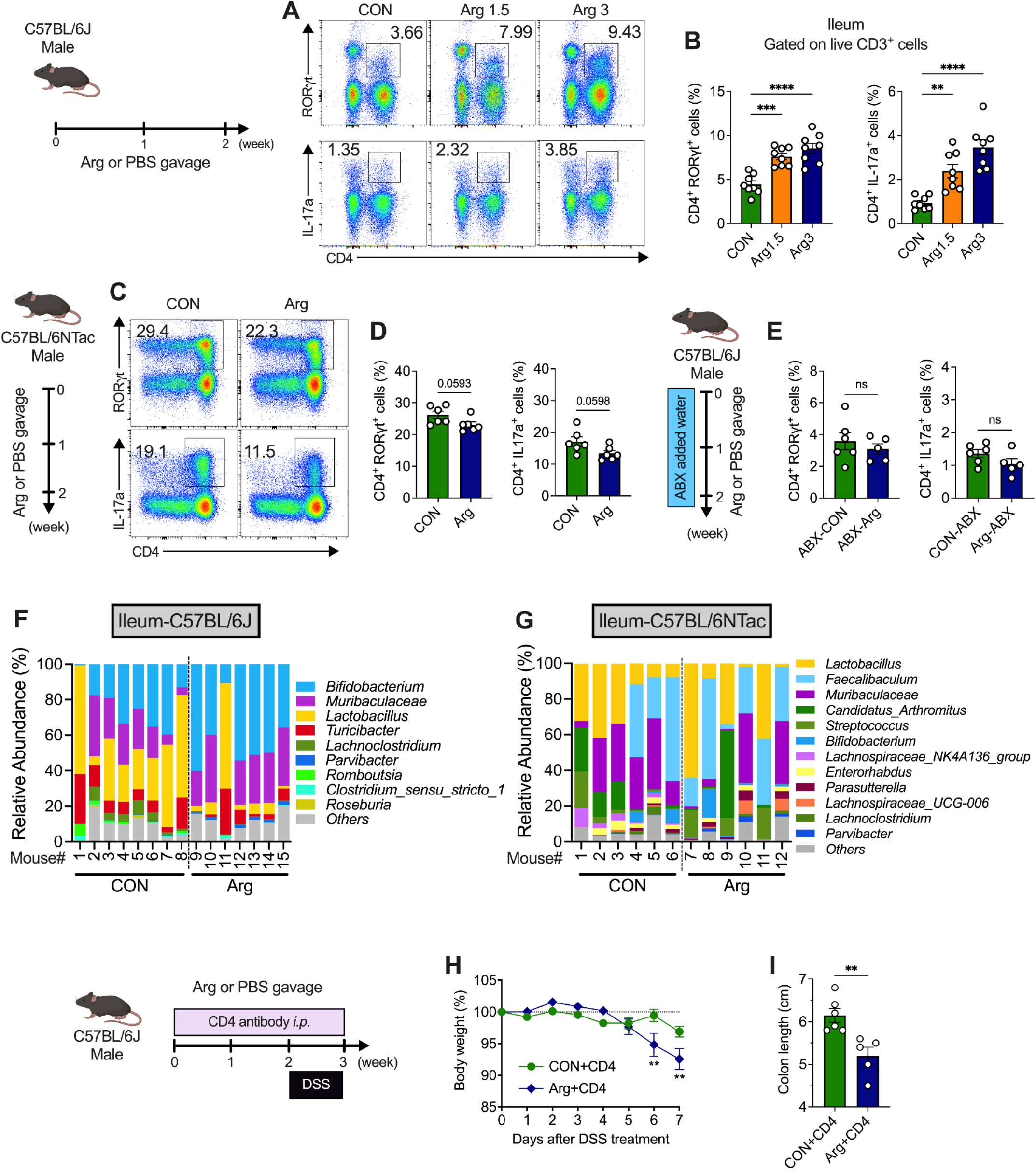
Microbiota-mediated CD4^+^ T cell modulation by dietary Arg is dispensable for colitis exacerbation. (A and B) SPF C57BL/6J (Jackson) male mice were gavaged daily with Arg at 1.5 mg/g (Arg-1.5) or 3 mg/g (Arg-3) body weight, or PBS (CON), for 2 weeks in the absence of DSS challenge (n = 8/group). (A) Representative ileal flow cytometry plots. (B) Frequencies of CD4⁺ Rorγt⁺ and CD4⁺ IL-17a⁺ cells among live CD3⁺ cells. (C and D) SPF C57BL/6NTac (Taconic) male mice were treated daily with Arg or PBS for 2 weeks (n = 6/group). (C) Representative flow cytometry plots. (D) Frequencies of CD4⁺ Rorγt⁺ and CD4⁺ IL-17a⁺ cells among live CD3⁺ cells. (E) Frequencies of ileal CD4⁺ Rorγt⁺ and CD4⁺ IL-17a⁺ cells in Jackson male mice administered an antibiotic cocktail (ABX) in drinking water and gavaged daily with Arg (ABX-Arg) or PBS (ABX-CON) for 2 weeks (n = 5-6/group). (F and G) Ileal microbiota composition in Jackson (samples from Figure 2A) and Taconic (samples from Figure 2C) male mice after 2 weeks of Arg or PBS gavage (n = 6-8/group). Each bar represents an individual mouse. (H-I) SPF C57BL/6J (Jackson) male mice were gavaged daily with Arg or PBS for 3 weeks and treated with anti-CD4 antibody, with 2% DSS administered in drinking water during week 2 for 7 days (n = 5-6/group). (H) Body weight percentage changes. (I) Colon length on Day 7. Data are presented as mean ± SEM; each symbol represents an individual mouse. Statistical analyses: one-way ANOVA with Tukey’s post hoc test (B), unpaired Welch’s t-tests (D, E, and I), and two-way ANOVA with Sidak test (H). *\*\*\*\*p* < 0.0001, *\*\*\*p* < 0.001, *\*\*p* < 0.01, *\*p* < 0.05; listed; ns, not significant. See also Figures S3-S6.

To assess changes to microbiota composition in Arg-treated mice that could be driving differential immune responses, we profiled the ileal microbiota of Arg- and PBS-treated mice from both Jackson and Taconic cohorts (Figures 2F and 2G). Arg administration significantly altered gut microbiota community composition, significantly enriching *Bifidobacterium* in Jackson mice (Figures S4C and S4D). Because small intestinal and colonic communities exhibit distinct T cell responses, we also profiled the colonic microbiota of Jackson mice (Figure S5A). Our results shown that the expansion of *Bifidobacterium* was strictly confined to the ileum in Jackson mice, exhibiting a spatial pattern consistent with the regional immune response. Given that *Bifidobacterium* species are known to promote Th17 differentiation ^28–29^, we isolated a native *Bifidobacterium* strain from the ileal contents and colonized ABX-treated mice (Figure S5B). Colonization with *Bifidobacterium* strain expanded ileal Th17 (CD4⁺ Rorγt⁺) cells; however, it did not exacerbate colitis (Figure S5C). The disconnect between the microbiota-driven immune phenotype and disease severity prompted us to question the involvement of CD4⁺ T cells in Arg-driven colitis exacerbation.

To address this, we evaluated whether Arg supplementation modulates T cell responses during active inflammation. Surprisingly, Arg gavage had no impact on intestinal Th17 (CD4⁺ Rorγt⁺ or CD4⁺ IL-17a⁺) populations in DSS-treated Jackson mice (Figure S5D). To further test functional requirement of CD4⁺ T cells in Arg-exacerbated colitis, we subsequently depleted them using a neutralizing antibody. Strikingly, Arg supplementation persistently aggravated DSS-induced colitis in the absence of CD4⁺ T cells (Figures 2H and 2I; Figure S6B). Together, these findings demonstrate that while dietary Arg modulates intestinal immune regulation in a microbiota-dependent manner, this crosstalk is distinct based on the presence or absence of intestinal inflammation, with CD4⁺ T cells being dispensable for Arg-driven colitis exacerbation.

### A novel gut *Clostridium* species enriched by dietary Arg exacerbates colitis

To interrogate the role of the gut microbiota in Arg-driven colitis exacerbation, we first depleted gut microbiota using ABX administration throughout Arg treatment and DSS challenge. Our results show that ABX treatment completely abolished the detrimental effects of Arg on colitis (Figures 3A-3D). ABX-Arg and ABX-CON mice were indistinguishable regarding body weight loss, colon shortening, and histological damage. Furthermore, we repeated the experiment in germ-free mice, in which Arg similarly failed to exacerbate colitis (Figures 3E and 3F), demonstrating that the gut microbiota is indispensable for Arg-driven colitis exacerbation.

**Figure 3.**
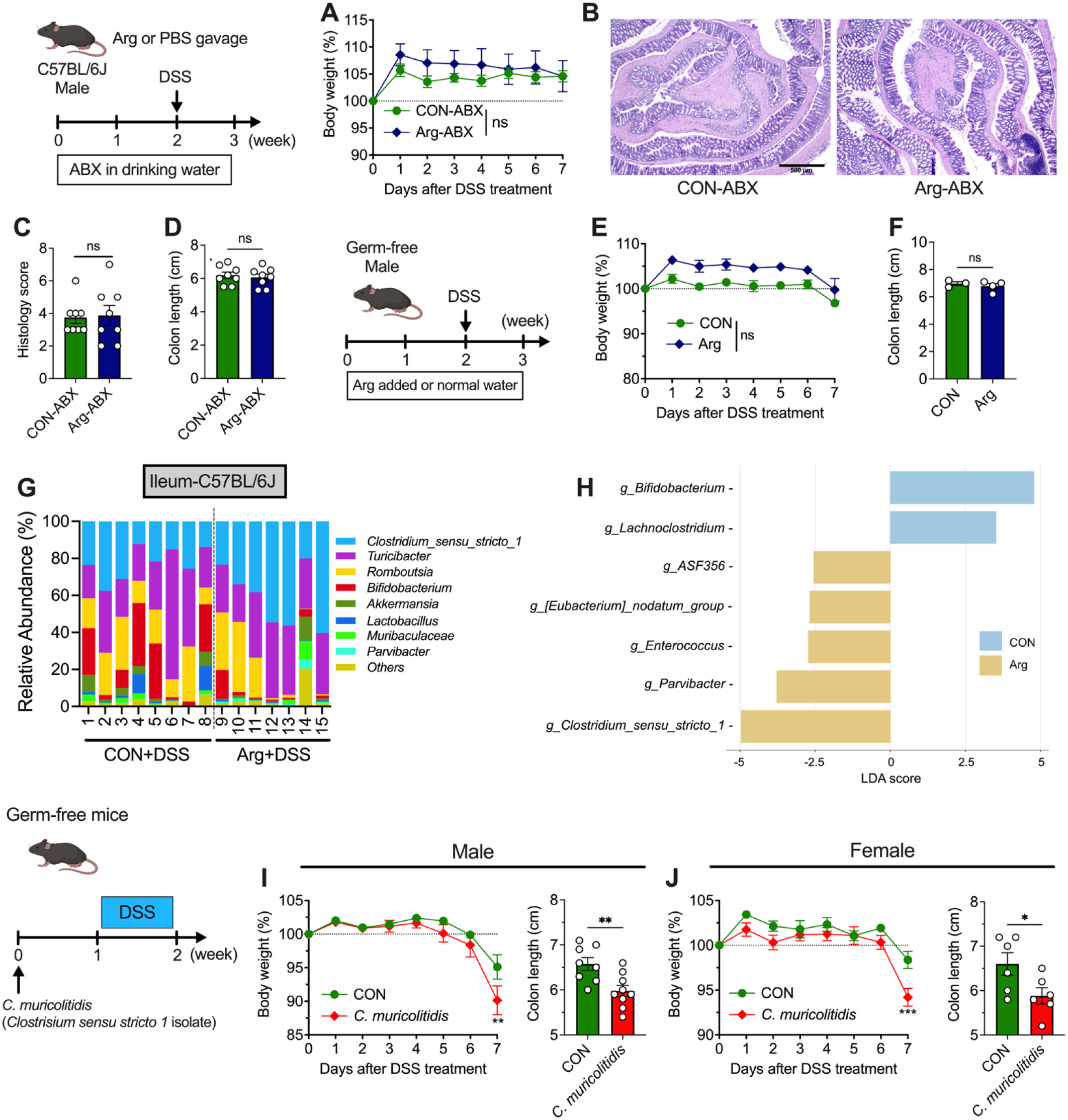
A novel gut *Clostridium* species enriched by dietary Arg exacerbates colitis. (A-D) SPF C57BL/6J (Jackson) male mice were treated with ABX in drinking water and gavaged daily with Arg (ABX-Arg) or PBS (ABX-CON) for 3 weeks, accompanied by 2% DSS in drinking water from week 2 for 7 days (n = 8/group). (A) Body weight percentage changes. (B) Representative colonic H&E sections. Scale bars, 500 μm. (C) Histology scores. (D) Day 7 colon length. (E and F) Germ-free (GF) C57BL/6J male mice were provided with Arg added or normal water and treated with 2% DSS for 7 days (n = 3-4/group). (E) Body weight percentage changes. (F) Day 7 colon length. (G) Ileal microbiota composition in DSS-treated male mice gavaged daily with Arg or PBS (n = 7-8 mice/group, samples from Figure 1A). (H) Enriched and depleted ileal bacterial genera in the Arg+DSS mice compared with CON+DSS mice were identified by LEfSe. (I and J) GF male (I) and female (J) C57BL/6J mice were monocolonized with *C. muricolitidis* or maintained germ-free (CON) and treated with 2% DSS in drinking water for 7 days (n = 6-9/group). Body weight percentage changes and day 7 colon length are shown. Data from 2 independent experiments. Data are presented as mean ± SEM; each symbol represents an individual mouse. Statistical analyses: two-way ANOVA with Sidak post hoc test (A, E, I, and J) and unpaired Welch’s t-tests (C, D, F, I and J). *\*\*\*p* < 0.001, *\*\*p* < 0.01, *\*p* < 0.05; ns, not significant. See also Figure S7 and S8.

Having established the requirement of the gut microbiota for Arg-mediated worsening of colitis, we next sought to identify the specific bacterial strains or microbial factors that mediate Arg-driven colitis exacerbation. Intestinal inflammation modifies the gut microenvironment, thereby restructuring the microbiota ^30–31^. Therefore, we hypothesized that dietary Arg impacts gut microbial composition differently under steady state versus inflammatory conditions. In support of this, 16S rRNA gene sequencing of ileal contents following DSS challenge revealed a distinct shift in dominant taxa from *Bifidobacterium* to *Clostridium sensu stricto 1* (Figure 3G). LEfSe analysis further confirmed that under inflammatory conditions, Arg administration significantly expanded *Clostridium sensu stricto 1*, whereas *Bifidobacterium* was not enriched but instead trended lower compared with controls (Figure 3H). These findings redirected our focus toward the gut microbiota composition dysregulation occurring during active inflammation. To test whether Arg exacerbates colitis independently of the two-week pretreatment period, we administered Arg exclusively during the 7 days of DSS exposure. Strikingly, short-term intake of Arg during DSS treatment was sufficient to exacerbate colitis (Figures S7A-S7C), supporting our hypothesis that the Arg-driven microbiota remodeling after inflammation is the key driver of colitis exacerbation. In line with this, *Clostridium sensu stricto 1* abundance was negatively correlated with colon length and body weight (Figures S7D and S7E), aligning with prior reports that positively associate this taxon with IBD ^32^. Taxon-specific qPCR confirmed that Arg also enriched *Clostridium sensu stricto 1* in the colonic contents of Jackson male mice (Figure S7F). Intriguingly, this taxon was undetectable in both Taconic mice and female Jackson mice, neither of which showed worsened colitis in response to dietary Arg. These findings point to *Clostridium sensu stricto 1* as a key driver, with its presence potentially dictating host responsiveness to dietary Arg during colitis.

To functionally validate *Clostridium sensu stricto 1* as a primary driver behind host susceptibility to Arg during colitis, we first cultured ileal contents from Jackson male mice and picked individual colonies, one of which was purified to clonality by three successive rounds of single-colony restreaking and retained as a live isolate (Figure S8A). Full-length 16S rRNA gene Sanger sequencing of this single isolate assigned it to *Clostridium sensu stricto 1*, with phylogenetic analysis placing it near known type strains without resolving species identity (Figure S8B). Whole-genome sequencing revealed an average nucleotide identity (ANI) of <85% to its closest relatives (Table S1), identifying it as a previously undescribed species that we named *Clostridium muricolitidis*. Recolonization of ABX pre-treated Jackson male mice with *C. muricolitidis* significantly shortened colons and aggravated histological damage (Figures S8C-S8F). Crucially, monocolonization of GF mice with *C. muricolitidis* exacerbated DSS-induced colitis in both males and females (Figures 3I and 3J). This finding supports a model where the sex discrepancy in Jackson mice is driven by variations in the gut microbiota background rather than intrinsic differences in host responsiveness to Arg or *C. muricolitidis*. Together, these results establish that Arg-driven colitis exacerbation depends on the gut microbiota, and a single previously uncharacterized *Clostridium* species enriched by Arg during active inflammation is sufficient to drive disease progression.

### Exogenous Arg enhances *C. muricolitidis* oxidative stress resistance during intestinal inflammation

Inter-bacterial interactions are known to impact microbial colonization and community structure ^33–34^. To determine whether Arg acts on *C. muricolitidis* independently of other resident microbes, we depleted native gut bacteria with ABX and then colonized mice with *C. muricolitidis* prior to Arg administration and DSS challenge. Notably, Arg treatment still expanded *C. muricolitidis* and aggravated colitis severity (Figures S9A-S9C), suggesting a potential direct effect of Arg on *C. muricolitidis*. To uncover the basis driving this direct response, we analyzed the genome of *C. muricolitidis* and performed functional annotation, which revealed an enrichment in amino acid transport and metabolism pathways (Figures S9D and S9E). Prokka annotation identified an ABC transporter complex (*artP*/Q/M), an Arg/agmatine antiporter (*adiC*), Arg biosynthetic genes (*argF*/G/H), and Arg decarboxylase (*speA*), with key genes (*speA*, *adiC*, *argH*, and *argG*) sharing homologs in reference strains (Figure 4A). Notably, *speA* represents a key Arg-consuming gene that we found to be enriched in IBD metagenomes (Figure 1N). These genomic features indicate that *speA* may serve as the primary route of Arg catabolism in *C. muricolitidis*.

**Figure 4.**
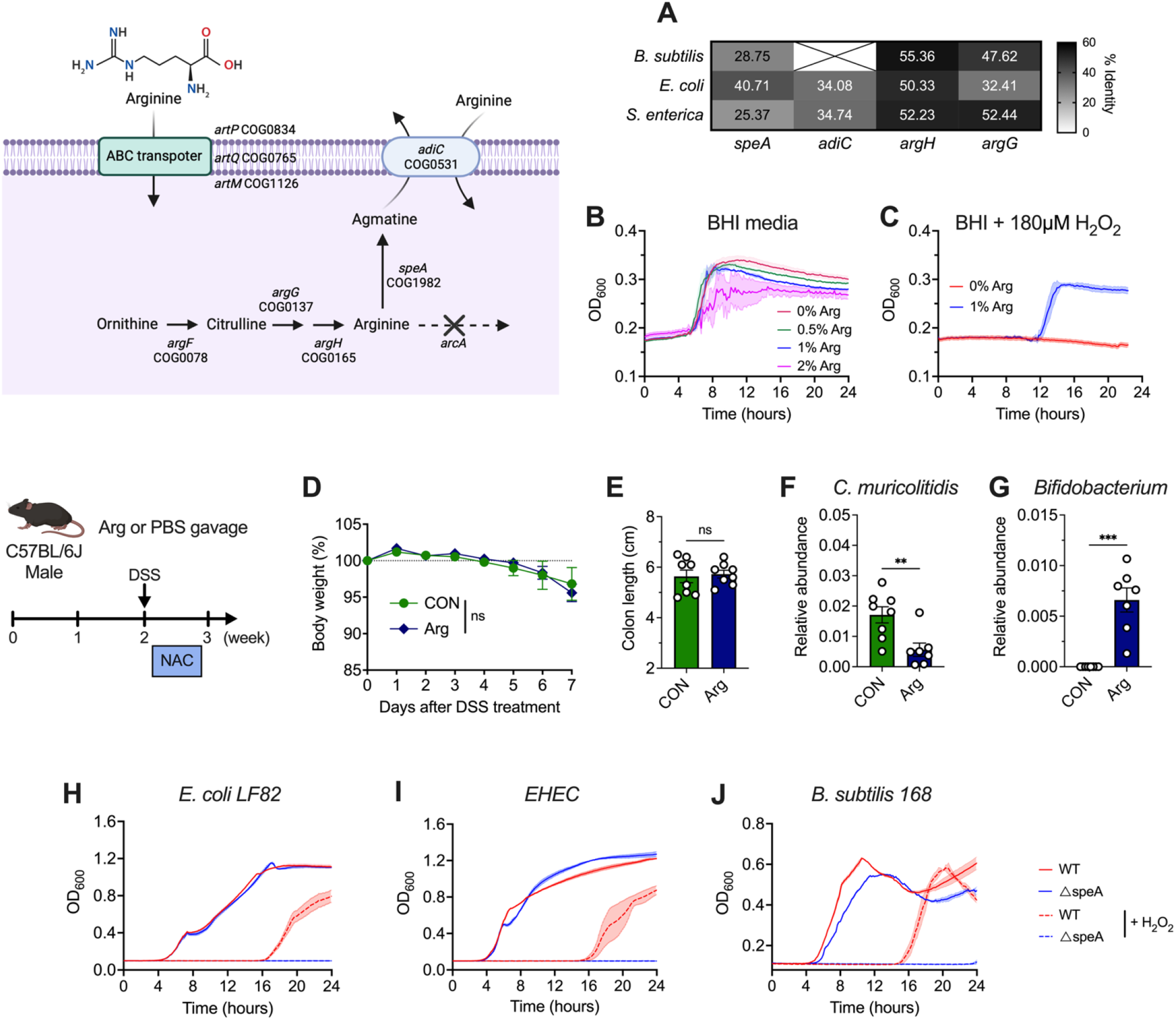
Exogenous Arg enhances *C. muricolitidis* oxidative stress resistance during intestinal inflammation. (A) Top hits in the *C. muricolitidis* genome for *speA, adiC, argH,* and *argG* with percent identity (listed) and compared to *Bacillus subtilis 168, E. coli, Salmonella enterica* via BLASTP (*E*-value < 9e^-14^). Crosses indicate absence of the corresponding gene in the reference genome. (B and C) *In vitro* growth of *C. muricolitidis* in BHI under the indicated conditions. (D–G) SPF C57BL/6J (Jackson) male mice were gavaged daily with Arg or PBS for 3 weeks, with 2% DSS and N-acetylcysteine (NAC) co-administered in drinking water during week 2 for 7 days (n = 7-8/group). (D) Body weight percentage changes. (E) Day 7 colon length. (F and G) Relative abundance of *C. muricolitidis* and *Bifidobacterium* in ileal content tested by specific qPCR. (H-J) *In vitro* growth of wild-type (WT) and *ΔspeA E. coli LF82* (H), *EHEC* (I), and *B. subtilis 168* (J) in BHI with or without H₂O₂. Data are presented as mean ± SEM; each symbol represents an individual mouse. Statistical analyses: two-way ANOVA with Sidak post hoc test (D), unpaired Welch’s t-tests (E), two-tailed Mann-Whitney test (F and G). *\*\*\*p* < 0.001, *\*\*p* < 0.01; ns, not significant. See also Figure S9.

To test the direct impact of exogenous Arg on *C. muricolitidis*, we first assessed whether it could directly fuel bacterial growth *in vitro*. However, Arg supplementation in BHI media did not enhance growth but instead modestly inhibited growth at higher concentrations (Figure 4B). Further, despite the established role of *speA* in bacterial acid resistance ^35^, Arg did not improve growth under acidic conditions (Figures S9F and S9G). In *Salmonella,* Arg metabolism, including *speA,* enhances resistance to phagocyte-derived oxidative stress ^36–37^. Given our *in vivo* observation that *C. muricolitidis* expands during acute inflammation characterized by the high oxidative stress, we reasoned that Arg might protect *C. muricolitidis* from oxidative damage. Supporting this hypothesis, exposure to oxidative stressor, hydrogen peroxide, completely suppressed *C. muricolitidis* growth *in vitro*, while 1% Arg supplementation remarkably rescued its growth (Figure 4C). To further validate this mechanism *in vivo*, we administered N-acetylcysteine (NAC) to scavenge ROS during DSS-induced inflammation with or without Arg supplementation. Indeed, NAC abolished both Arg-exacerbated colitis and *C. muricolitidis* expansion (Figures 4D-4F). In contrast, *Bifidobacterium* abundance increased, reverting to a trend similar to that in non-inflamed conditions (Figure 4G). Together, these findings indicate that Arg promotes *C. muricolitidis* expansion by enhancing its resistance to oxidative stress within the inflamed gut.

To obtain direct genetic evidence that *speA* mediates this oxidative stress tolerance, genetic functional validation was required. Because *C. muricolitidis* is a novel strain currently lacking established genetic tools, we generated Δ*speA* mutants in three genetically tractable bacterial models spanning both Gram-negative and Gram-positive taxa: the IBD-associated adherent-invasive *E. coli LF82* ^38^, the food-borne pathogen enterohemorrhagic *E. coli 8624* (*EHEC*) ^39–40^, and the Gram-positive model organism *B. subtilis 168*. While Δ*speA* mutants exhibited growth kinetics comparable to WT strains in normal liquid media, deletion of *speA* markedly compromised bacterial growth upon exposure to H_2_O_2_-induced oxidative stress across all three species (Figures 4H-4J). These results establish that *speA* is functionally required for survival in high oxidative stress conditions in both a model Gram-negative and Gram-positive bacteria, highlighting a protective mechanism conserved across diverse bacterial lineages. Given that Arg deiminase (*arcA*) was also elevated in IBD metagenomes (Figure 1N), and previous studies reported that Arg deiminase related pathways can generate ATP to fuel bacterial growth ^41^, we evaluated the influence of exogenous Arg on four *arcA*-encoding human gut isolates (*Lactococcus lactis*, *Eggerthella lenta*, *Collinsella aerofaciens*, and *Clostridium sporogenes*). In contrast to *C. muricolitidis*, Arg supplementation under standard, non-stress conditions markedly enhanced the growth of all four *arcA*-encoding strains (Figures S9H-S9K). Crucially, deleting Arg deiminase in *C. sporogenes* ^42^ abolished this Arg-induced growth enhancement (Figure S9L). Together, these results delineate two distinct modes of bacterial Arg utilization, while *arcA* directly fuels bacterial growth under normal conditions, the *speA*-dependent pathway confers oxidative stress tolerance, thereby supporting bacterial growth under oxidative stress environments.

### *C. muricolitidis* exacerbates colitis by impairing epithelial regeneration via a Thbs1-TGF-β axis

To define how the host responds to *C. muricolitidis* during active inflammation, we performed bulk RNA sequencing on distal colonic tissue from control or *C. muricolitidis*-colonized DSS treated mice. Differentially expressed transcripts were predominantly enriched in cell cycle and cell division, with the proliferation marker *Mki67* markedly downregulated in colonized mice (Figures 5A and 5B), indicating that *C. muricolitidis* compromises tissue regeneration during colitis. Among the upregulated transcripts, *Thbs1* (encoding thrombospondin-1) emerged as one of the most markedly induced genes (Figure 5B). Given that Thbs1 is a negative regulator of tissue repair and healing ^43–45^, we reasoned that aberrant Thbs1 elevation might mediate this proliferative defect. Immunofluorescence staining confirmed that Thbs1 protein levels were markedly elevated and localized to damaged mucosal sites in Arg-treated mice (Figure 5C). Corroborating these murine findings, Thbs1 levels were similarly elevated in colonic tissues from patients with ulcerative colitis, Crohn’s disease, and colorectal cancer relative to non-inflamed/normal controls (Figure 5D), highlighting the clinical relevance of Thbs1 induction in human IBD. To directly test whether Thbs1 is functionally required for *C. muricolitidis*- and Arg-driven pathogenesis, we used *Thbs1*-knockout (*Thbs1*^⁻/⁻^) mice. Notably, *C. muricolitidis* colonization failed to exacerbate colitis in *Thbs1*^⁻/⁻^ mice (Figures 5E). Likewise, Arg supplementation did not aggravate colitis in *Thbs1*^⁻/⁻^ male mice compared with the control group (Figures 5F). Collectively, these genetic loss-of-function experiments demonstrate that Thbs1 is required for *C. muricolitidis*- and Arg-induced exacerbation of intestinal inflammation.

**Figure 5.**
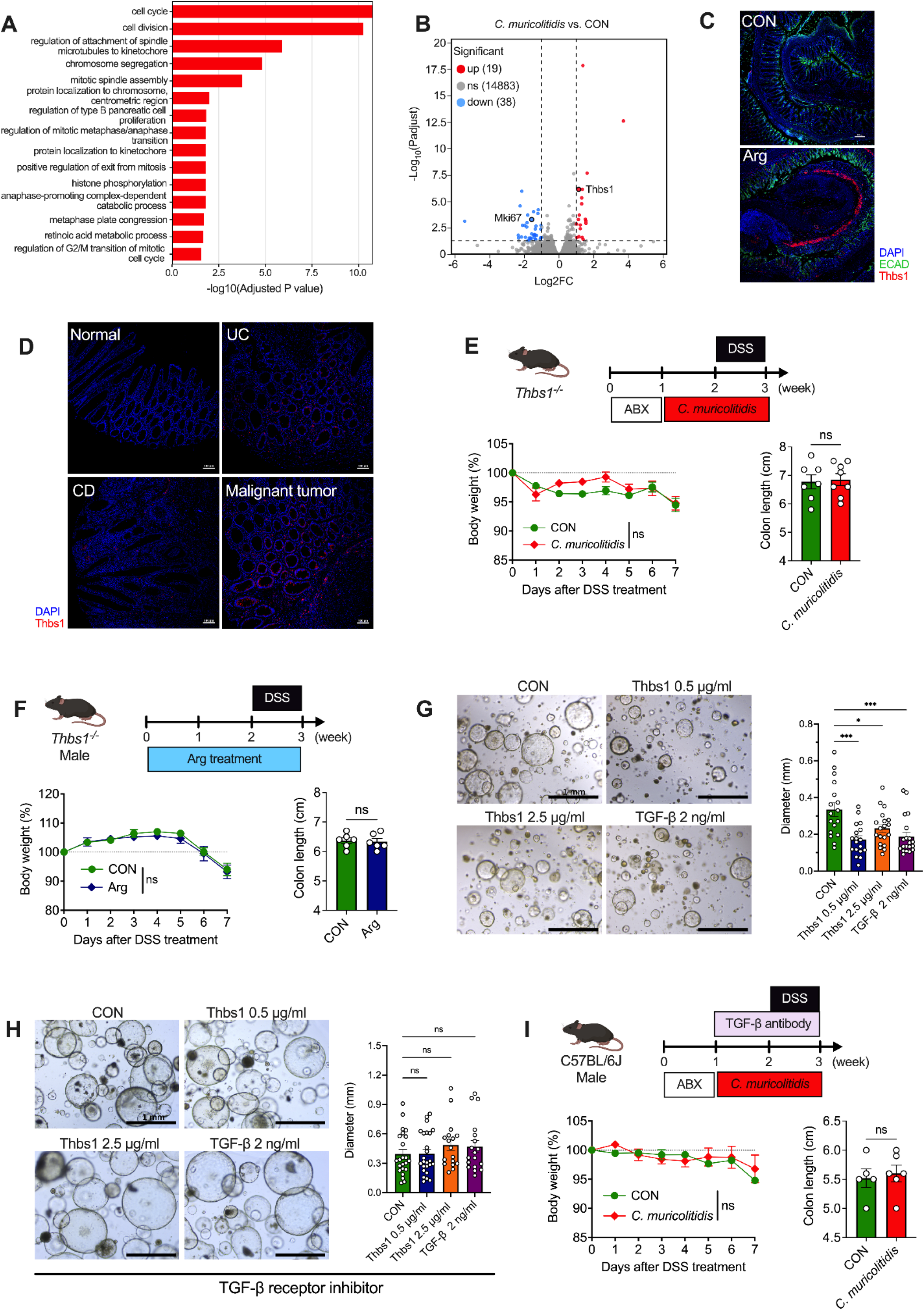
*C. muricolitidis* exacerbates colitis by impairing epithelial regeneration via a Thbs1-TGF-β axis. (A and B) Bulk RNA-seq of distal colon from control or *C. muricolitidis* colonized C57BL/6J mice challenged with DSS in drinking water (n = 3/group, samples from Figure S9). (A) Gene ontology terms enriched among differentially expressed genes. (B) Volcano plot. Differentially expressed genes were defined by an adjusted *p* < 0.05 and an absolute log2 fold change > 1. (C) Representative colonic immunofluorescence for Thbs1 (red), ECAD (green), and DAPI (blue) in SPF C57BL/6J (Jackson) male mice gavaged daily with Arg or PBS (n = 5/group) and challenged with DSS (scale bar, 100 μm). (D) Representative immunofluorescence for Thbs1 (red) and DAPI (blue) in human colonic tissue cohort containing non-inflammatory colon tissue (n = 3), colitis (n = 3), Crohn’s disease (n = 3), and neoplasia/malignant tumor (n = 3). Two replicate cores were analyzed per case (scale bar, 100 μm). (E) *Thbs1^-/-^* mice were pretreated with ABX and orally gavaged with *C. muricolitidis* or control vehicle prior to and during 2% DSS exposure (n = 7-8/group). Body weight changes (left) and day 7 colon length (right) are shown. (F) *Thbs1^-/-^* male mice were treated with Arg or normal water for 3 weeks; 2% DSS was given in the drinking water from week 2 for 7 days (n = 6/group). Body weight changes (left) and day 7 colon length (right) are shown. (G and H) Representative images and quantification of colonic spheroids exposed to Thbs1 (0.5 or 2.5 µg/ml) or TGF-β (2 ng/ml) in the absence (G) or presence (H) of the TGF-β receptor inhibitor (500 nM). Scale bars, 1 mm. (I) ABX-pretreated SPF C57BL/6J male mice were colonized with *C. muricolitidis* or vehicle (CON), administered anti-TGF-β antibody, and challenged with DSS in drinking water for 7 days from week 2 (n = 5-6/group). Body weight changes (left) and day 7 colon length (right) are shown. Data are presented as mean ± SEM; each symbol represents an individual spheroid (G and H) or an individual mouse (E, F, and I). Statistical analyses: one-way ANOVA with Tukey’s post hoc test (G and H), two-way ANOVA with Sidak post hoc test (E, F, and I, left), and unpaired Welch’s t-tests (E, F, and I, right). *\*\*\*p* < 0.001, *\*p* < 0.05; ns, not significant.

To directly test whether Thbs1 suppresses epithelial regeneration, we turned to an *in vitro* colonic spheroid model. Treatment with recombinant Thbs1 significantly reduced spheroid diameter, remarkably mimicking the inhibitory effect of recombinant TGF-β (Figure 5G). Because Thbs1 is a major activator of latent TGF-β ^46^, and TGF-β is a canonical inhibitor of intestinal epithelial proliferation ^47^, we reasoned that Thbs1 restrains epithelial regeneration by activating latent TGF-β. Supporting this, pharmacological blockade of TGF-β receptor signaling completely abrogated the suppressive effect of Thbs1 on spheroid growth (Figure 5H). To determine whether this Thbs1-TGF-β axis drives disease exacerbation *in vivo*, *C. muricolitidis*-colonized mice were treated with a TGF-β-neutralizing antibody during DSS challenge (Figure 5I). Upon TGF-β blockade, *C. muricolitidis*-colonized and control mice displayed indistinguishable body weight trajectories and colon lengths. Together, these findings support a mechanistic model where *C. muricolitidis* promotes Thbs1 expression and triggers TGF-β activation, thereby impairing epithelial repair and exacerbating colitis.

### Translocation of *C. muricolitidis* promotes myeloid-derived Thbs1 production via NF-κB signaling

Myeloid cells are important sources of matricellular proteins in the inflamed intestine, and a recent spatial atlas of murine colitis identified *Thbs1* (encoding the matricellular protein thrombospondin-1) as a defining transcript of lamina propria monocytes ^48^. Therefore, we hypothesized that elevated Thbs1 originated from myeloid cells. To determine the cellular source of Thbs1 in *C. muricolitidis*-exacerbated colitis, we profiled colonic myeloid cells from *C. muricolitidis* colonized and control mice. Flow cytometry demonstrated a significant expansion of the total CD11b⁺ myeloid compartment in colonized mice, driven primarily by MHC-2^low^ Ly6C^high^ monocytes and CD11b⁺ Ly6G⁺ neutrophils (Figure 6A; Figures S10A-D; S10G). To establish the cell-type-specific role of Thbs1, we colonized *LysM-Cre*;*Thbs1^fl/fl^* mice with *C. muricolitidis*, which conditionally lack *Thbs1* in myeloid cells (Figure 6B). Our results shown that *C. muricolitidis* failed to exacerbate colon shortening or weight loss in these conditional knockout mice, confirming that myeloid-derived Thbs1 is required for *C. muricolitidis*-driven colitis exacerbation. Consistently, the exacerbating effect of Arg on DSS-induced colitis was completely abolished in *LysM-Cre*;*Thbs1^fl/fl^* male mice (Figure 6C). Co-immunofluorescence staining confirmed colocalization of Thbs1 with CD68⁺ myeloid cells in Arg-supplemented mice (Figure 6D). To test whether monocyte/macrophage cells are the primary source of Thbs1 and required for the disease exacerbation, *C. muricolitidis* colonized mice were treated with clodronate liposomes prior to DSS challenge to deplete these cells. Monocyte/macrophage depletion completely abolished the exacerbated phenotype (Figure 6E; Figure S10E), indicating that the colitogenic activity of *C. muricolitidis* requires these cells. To extend these findings to human disease, single-cell transcriptomic profiling of IBD patient tissues confirmed that *THBS1* expression is significantly elevated in patients compared to healthy controls and is predominantly restricted to myeloid lineages, particularly monocyte/macrophage subsets (Figure S10F).

**Figure 6.**
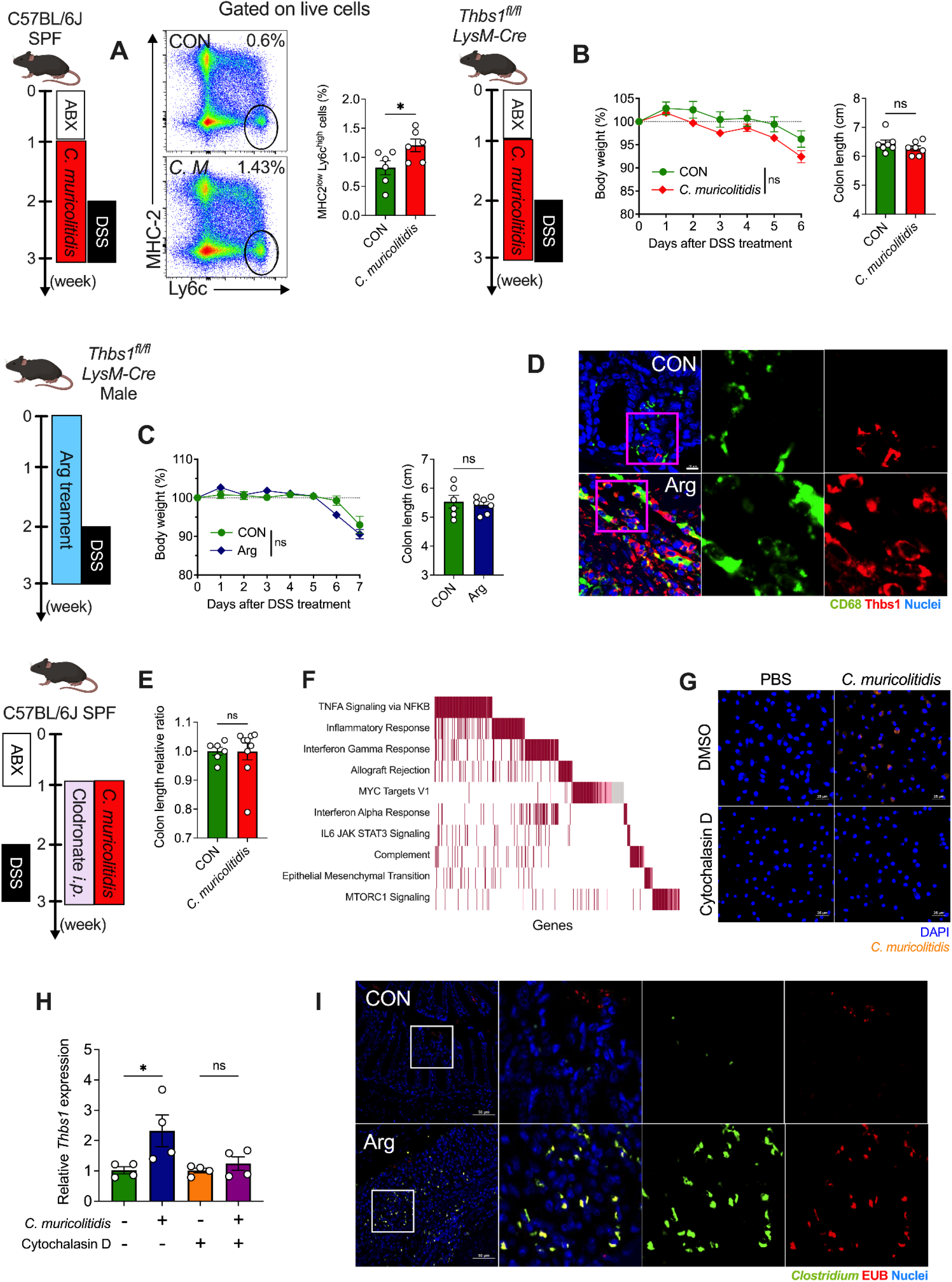
Translocation of *C. muricolitidis* promotes myeloid-derived Thbs1 production via NF-κB signaling. (A) SPF C57BL/6J male mice were colonized with *C. muricolitidis* and given 2% DSS in drinking water for 7 days (n = 6/group). Representative colonic flow cytometry plots and percentage of MHC-II^low^ Ly6C^high^ monocytes. (B) *Thbs 1^fl/fl^ LysM-Cre* female mice were pretreated with ABX and orally gavaged with *C. muricolitidis* or control vehicle prior to and during 2% DSS exposure (n = 7/group). Body weight changes (left) and day 7 colon length (right) are shown. (C) *Thbs 1^fl/fl^ LysM-Cre* male mice were provided with Arg added or normal water and treated with 2% DSS for 7 days (n = 6-7/group). Body weight changes (left) and day 7 colon length (right) are shown. (D) Representative colonic immunofluorescence images of CD68 (green), Thbs1 (red), and nuclei (blue) in mice gavaged daily with Arg or PBS (CON) after DSS treatment. Scale bar, 10 μm. (E) SPF C57BL/6J male mice were colonized with *C. muricolitidis* and administered clodronate liposomes intraperitoneally, with 2% DSS in drinking water for 7 days (n = 6-9/group). Colon length relative to CON (left) and body weight at day 7 (right). Data from two independent experiments. (F) Hallmark gene set enrichment among genes differentially expressed in BMDMs stimulated with *C. muricolitidis* versus PBS control (CON). (G) Representative images of BMDMs incubated with fluorescently labeled *C. muricolitidis* (orange) in the presence or absence of cytochalasin D, with nuclei counterstained by DAPI. Scale bar, 25 μm. (H) Thbs1 gene expression in BMDMs stimulated with *C. muricolitidis* in the presence or absence of cytochalasin D (n = 4/group). (I) Representative colonic fluorescence in situ hybridization images of a *Clostridium*-targeting probe and the universal bacterial probe EUB338 in mice gavaged daily with Arg or PBS (CON) after DSS treatment. (n = 4-5/group). Scale bar, 50 μm. Data are presented as mean ± SEM; each symbol represents an individual mouse. Statistical analyses: unpaired Welch’s t-tests (A, B, C, E), two-way ANOVA with Sidak post hoc test (B and C) and one-way ANOVA with Tukey’s post hoc test (H). *\*p* < 0.05; ns, not significant. See also Figure S10-S12.

We next investigated whether *C. muricolitidis* directly induces *Thbs1* in macrophages, using bone marrow-derived macrophages (BMDMs) as an *in vitro* model. The expression of *Thbs1* was significantly upregulated in BMDMs when stimulated with heat-killed *C. muricolitidis*, but not with cell-free supernatants (Figures S11A and S11B), indicating that the inducing signal is a heat-stable bacterial component rather than a secreted factor. This response was not restricted to *C. muricolitidis*, as our previously isolated *Bifidobacterium* strain and *C. sporogenes* elicited comparable *Thbs1* expression, whereas *E. coli* had no effect (Figures S11C and S11D), suggesting the response is stimulated by cell components specific to certain Gram-positive taxa rather than a universal microbial ligand. Inhibition of TLR2, TLR4, or TGF-β signaling did not block *Thbs1* induction (Figures S11E and S11F), ruling out these classical surface pattern-recognition receptors and cytokine pathways. To further investigate the underlying mechanism, RNA-seq analysis of *C. muricolitidis*-stimulated BMDMs was performed. Hallmark gene set enrichment identified NF-κB signaling as the top enriched pathway (Figure 6F; Figure S11G). Furthermore, a substantial fraction of the 32 genes co-upregulated *in vitro* (BMDMs) and *in vivo* (colonic tissue) were related to the canonical NF-κB pathway (Figure S11H). Given prior evidence that the *Thbs1* promoter contains putative NF-κB binding sites ^49–50^, we stimulated BMDMs in the presence of the NF-κB inhibitor, which abolished *Thbs1* induction (Figure S11I). Given that extracellular surface receptor inhibition failed to block this response, we hypothesized that the signal is sensed intracellularly following bacterial internalization. Indeed, BMDMs efficiently phagocytosed fluorescently labeled *C. muricolitidis*, and inhibiting actin polymerization with cytochalasin D abolished both bacterial uptake and *Thbs1* induction (Figure 6G and 6H). Thus, bacterial phagocytosis is required for NF-κB activation and subsequent *Thbs1* production in response to *C. muricolitidis*.

To determine whether non-viable bacterial components are sufficient to trigger this mechanism *in vivo*, mice were gavaged with heat-killed *C. muricolitidis* prior to DSS challenge. Surprisingly, heat-killed bacteria neither exacerbated colitis nor recruited myeloid cells (Figures S12A-S12G). Given prior studies showing that bacteria can penetrate intestinal barrier and reach the epithelium during intestinal inflammation ^51^, and our *in vitro* evidence that direct phagocytosis is required, we postulated that *C. muricolitidis*-mediated colitis exacerbation and myeloid cell recruitment required tissue infiltration. We evaluated bacterial localization via fluorescence *in situ* hybridization (FISH), which revealed abundant bacterial signals penetrating the colonic mucosa of Arg-supplemented DSS-treated mice, the majority of which co-localized with a *Clostridium*-specific probe (Figure 6I). These results indicate that active mucosal colonization and translocation by live bacteria are required to reach and stimulate macrophages.

Together, these results support a model in which *C. muricolitidis* expands during colitis and translocates into the colonic mucosa, where its phagocytosis by infiltrating monocyte/macrophage cells activates NF-κB signaling to drive colitogenic Thbs1 production.

### Arg-metabolizing pathobionts are associated with human IBD

Having established that the murine-derived *C. muricolitidis* has Arg metabolic potential and contributes to worsened colitis, we next investigated whether a human IBD-relevant pathobiont utilizes a similar Arg-dependent mechanism to expand during inflammation, supporting the clinical relevance of this Arg-microbiota-colitis axis. We first analyzed gut bacterial genomes from the PRISM dataset ^52^, focusing on the genera *Clostridium* and *Bifidobacterium*, which exhibited pronounced responsiveness to dietary Arg in our study. Among these taxa, *Clostridium perfringens* displayed a strong positive correlation with fecal calprotectin, a marker of IBD severity (Figure 7A). Phylogenetically, *C. perfringens* belongs to *Clostridium sensu stricto 1*, sharing the same genus with *C. muricolitidis*. Comparative genomic profiling of representative *Clostridium sensu stricto 1* strains demonstrated that *C. perfringens* also encodes Arg metabolic genes, including *arcA*, *speA*, and *adiC*, pointing to its functional capability in Arg utilization (Figure 7B). Given that *C. perfringens* has been reported to aggravate colitis ^53–54^, these findings suggest that *C. perfringens* may represent a human-associated pathobiont that parallels the function of *C. muricolitidis,* where *C. perfringens* Arg utilization allows for expansion in the context of intestinal inflammation contributing to colitis. To test whether this Arg metabolic pathways in *C. perfringens* confer growth benefits, we performed *in vitro* growth assays. Results showed that Arg supplementation directly enhanced the growth and oxidative stress resistance of *C. perfringens* (*Clostridium perfringens ATCC 13124*) (Figure 7C), aligning with our previous findings on bacterial *arcA* and *speA*. We next investigated whether *C. perfringens* elicits host immune responses similar to *C. muricolitidis*, particularly regarding macrophage *Thbs1* induction. Using *in vitro* BMDM models, we found that *C. perfringens* was actively phagocytosed and upregulated *Thbs1* expression (Figure 7D and 7E), parallel to our findings with *C. muricolitidis*. These findings suggest that the axis connecting dietary Arg, bacterial metabolism, host immunity, and IBD progression may also be functional in human pathobionts, highlighting *C. perfringens* as a potential driver linking diet-microbiota interactions to intestinal inflammation.

**Figure 7.**
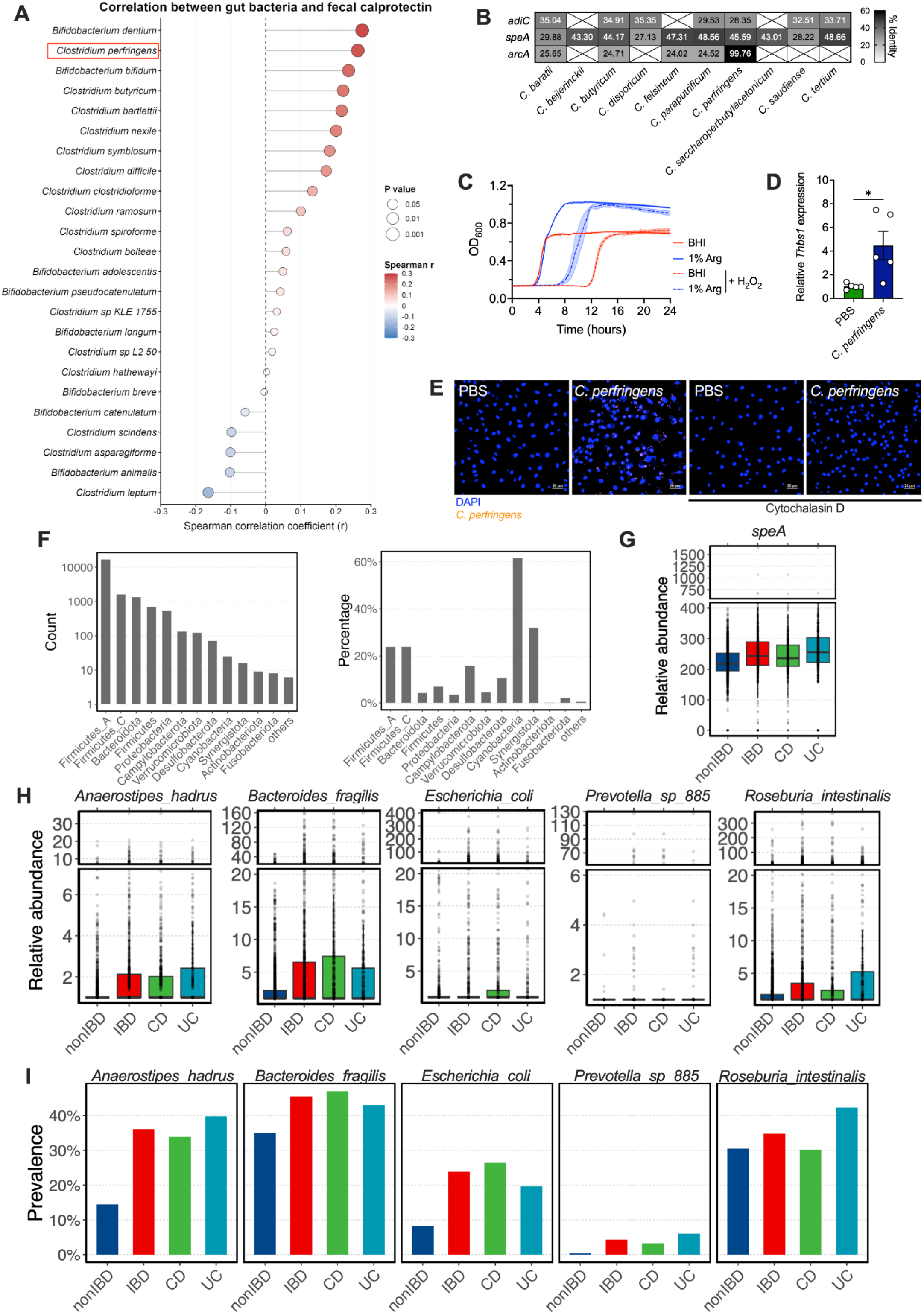
Arg-metabolizing pathobionts are associated with human IBD. (A) Spearman correlation between the relative abundance of *Clostridium* and *Bifidobacterium* species and fecal calprotectin, re-analyzed from the PRISM dataset (PRJNA400072). (B) Sequence identity of target genes across selected *Clostridium* species. Heatmap showing the amino acid sequence identity (%) of reference genes (*adiC* from *Escherichia coli strain K12*, *speA* from *Bacillus subtilis strain 168*, and *arcA* from *Clostridium perfringens strain 13/Type A*) against target *Clostridium* genomes via BLASTP. Crosses denote the absence of a detectable gene homolog in the corresponding genome. (C) *In vitro* growth of *C. perfringens* in BHI under the indicated conditions with or without 240 µM hydrogen peroxide. (D) Thbs1 expression in BMDMs stimulated with heat-killed *C. perfringens.* Data are presented as mean ± SEM. Statistical analyses: unpaired Welch’s t-tests (D). *\*p* < 0.05; listed. (E) Representative images of BMDMs incubated with fluorescently labeled *C. perfringens* in the presence or absence of cytochalasin D, with nuclei counterstained by DAPI. Scale bar, 25 μm. (F) Taxonomic distribution and prevalence of *speA* in the human gut microbiome. Total counts (left) and percentages (right) of *speA*-carrying genomes across different bacterial phyla from 204,938 reference genomes. (G) Relative abundance of *speA* in healthy controls and patients with IBD across HMP and HMP2 metagenomic cohorts. Healthy (HMP; n = 1,793; PRJNA48479) and IBD (HMP2/iHMP; n = 1,317; PRJNA398089) samples were compared using the Kruskal-Wallis test followed by the post-hoc Dunn’s test with P-value adjusted for multiple comparison using Holm’s method. Data are presented as box and whisker plots. (H and I) Relative abundance and prevalence of five *speA*-encoding bacterial species (*A. hadrus, E. coli, B. fragilis, P. sp885* and *R. intestinalis*) in healthy controls versus IBD patients from HMP and HMP2 metagenomic cohorts. Healthy and IBD samples were compared using the Kruskal-Wallis test followed by the post-hoc Dunn’s test with P-value adjusted for multiple comparison using Holm’s method. Summary statistics for G-I can be found in Tables S3-4. Species with >1% mean abundance in either cohort with a log fold change > 1.2 and an adjusted P < 0.05 are displayed.

To broaden our scope and identify other gut microbes capable of Arg utilization during intestinal inflammation, we investigated the prevalence of *speA* across the human gut microbiota using a comprehensive database of 204,938 reference genomes ^55^. The *speA* gene was broadly distributed across diverse taxa, with predominant representation in Firmicutes and Cyanobacteria (Figure 7F). Metagenomic profiling of the HMP and HMP2 cohorts demonstrated a significant elevation in the relative abundance of *speA* in patients with IBD compared with healthy controls (Figure 7G; Table S3). Crucially, species-level analysis identified several human gut microbes harboring *speA* were significantly enriched in IBD, including *A. hadrus, E. coli, B. fragilis, P. sp885* and *R. intestinalis* (Figure 7H and I; Table S4). Next, we interrogated whole genome sequences from a defined consortium of ileal mucosal-associated bacteria collected from Crohn’s disease patients at Cedars-Sinai Medical Center. Similar to the HMP IBD cohort, we found *speA* distributed across mucosal associated Bacillota and Bacteroidota clinical isolates including *B. fragilis*, *Phocaicola vulgatus*, *Phocaicola dorei*, *Enterocloster bolteae*, *Bacteroides thetaiotaomicron*, *Bacteroides uniformis*, *Bacteroides cellulosilyticus*, *Clostridium symbiosum*, *Mediterraneibacter gnavus*, *Thomasclavelia ramosa* and *Clostridium spiroforme*. Together, these results demonstrate widespread enrichment of *speA*-harboring bacteria and associated Arg metabolic pathways in IBD, pointing to a potentially conserved microbial contribution to IBD progression.

## Discussion

Dietary management is a cornerstone of IBD care, with current clinical guidelines endorsing defined nutritional strategies for the induction and maintenance of remission ^56–57^. However, lacking predictive frameworks, patients are forced to evaluate dietary efficacy through an empirical trial-and-error process, where they individually navigate dietary suitability and fluctuating disease responses ^58^. Under this paradigm, a substantial proportion of patients derive no clinical benefit or even experience disease exacerbation ^18, 59^. Unraveling the determinants of these varied individual responses is essential to transition toward patient-tailored nutrition, as unguided dietary supplementation remains largely ineffective.

Consistent with this broader challenge, our study demonstrates that dietary Arg supplementation yields discordant outcomes in experimental colitis. Variations in diet composition, administration route, disease model, or host sex cannot account for this divergence. Instead, we establish that dietary Arg exerts a microbiota baseline dependent effect, suggesting that conflicting findings in the literature stem from distinct baseline microbial profiles rather than methodological discrepancies. While microbial modulation of dietary substrates is well recognized, as exemplified by Arg consuming *Proteobacteria* shaping antitumor immunity via regulatory T cell suppression ^60^, the precise mechanism governing this colitis phenotype remains unresolved. Deciphering the active mechanism and identifying the underlying bacterial functional genes provides a solid foundation for precision dietary interventions and predicting Arg responsiveness in IBD.

The gut microbiota extensively metabolizes dietary components into bioactive small molecules that modulate host physiology, frequently reshaping or counteracting the intrinsic bioactivity of dietary substrates. For example, *Enterocloster* species conjugate oleic acid with putrescine via nonribosomal peptide synthetases to generate N-oleoylputrescine (NOP), a novel microbial metabolite that directly attenuates NF-κB activation and iNOS expression in myeloid cells ^61^. In contrast, while *C. muricolitidis* harbors the metabolic capacity to metabolize Arg, its immunomodulatory effect on the host does not appear to strictly depend on metabolite output. Instead, Arg and *C. muricolitidis* influence colitis through two functionally uncoupled mechanisms. First, Arg serves as a context-dependent driver for bacterial expansion. Specifically, in *C. muricolitidis*, which possesses the Arg decarboxylase gene *speA*, Arg promotes resistance to oxidative stress during active inflammation. However, disease exacerbation by this pathobiont is not directly driven by its metabolic capabilities, but through an independent host-microbe axis. *C. muricolitidis* infiltrates colonic tissue and activates macrophage Thbs1, a pathogenic process functionally uncoupled from Arg utilization. Consequently, predicting the impact of Arg in colitis relies primarily on baseline microbiota profiling, specifically to identify specific bacterial strains capable of both utilizing Arg and the immunomodulatory/disease modulatory potential of these microbes.

Translating this predictive framework into targeted Arg supplementation for IBD patients initially requires identifying specific Arg-responsive IBD-associated bacterial strains. While genomic screening can pinpoint candidate strains capable of expanding, several physiological and mechanistic hurdles complicate this strategy. First, although candidate genes exhibit consistent functional activity across diverse taxa *in vitro*, *in vivo* bacterial fitness is heavily modulated by environmental factors, including luminal pH gradients, oxidative stress, and interspecies competition ^62–63^. Furthermore, alternative mechanisms driving Arg-mediated bacterial expansion remain uncharacterized. Notably, dietary Arg enriches *Bifidobacterium* within the small intestine during non-inflamed conditions through an unidentified pathway. Uncovering these unrecognized diet-microbe interactions beyond established *speA*- and *arcA*-mediated pathways is critical for constructing robust predictive models in precision nutrition.

A further consideration is the other impacts of Arg on bacterial mechanisms in colitis. In *cgr2⁺ Eggerthella lenta* (*E. lenta*) which have Arg-metabolic pathways ^64^, Arg promotes bacterial growth *in vitro*. However, Arg supplementation mitigates DSS-colitis disease severity by suppressing the activity of Cgr2 enzyme, which is responsible for Th17 induction, and thereby conferring protection against colitis ^26^. Arg thus suppresses the pathogenic effector in *E. lenta* while simultaneously promoting bacterial growth via catabolic pathways such as the *arcA*-mediated Arg deiminase pathway, ultimately driving divergent disease outcomes. These multifaceted effects highlight the profound yet unpredictable roles of Arg in host–microbe interactions. Consequently, rigorously designed *in vivo* experiments and robust empirical data are essential to elucidate how Arg modulates the specific roles of distinct strains in colitis.

In conclusion, these findings establish the gut microbiota as the determinant of the divergent responses to dietary Arg in colitis. By defining the specific bacterial genes and host pathways that dictate individual responses, our work provides a mechanistic foundation for personalized and targeted nutritional strategies.

### Experimental Model Details

#### Mice

All animal procedures were approved by the Institutional Animal Care and Use Committee at the University of Wisconsin–Madison (Protocol No. M006785). Specific-pathogen-free (SPF) C57BL/6J and C57BL/6NTac wild-type mice were purchased from The Jackson Laboratory (Bar Harbor, ME, USA) and Taconic Biosciences (Rensselaer, NY, USA). *Il10^-/-^* mice (B6.129P2-*Il10*^tm1Cgn^/J, #002251) were purchased from The Jackson Laboratory and bred in-house. *Thbs1^-/-^* mice (B6.129S2-*Thbs1*^tm1Hyn^/J, Jackson, #006141) and myeloid-cell-specific knockout (*LysM-Cre*;*Thbs1^fl/fl^*) mice were generously provided by Dr. Bo Liu and Dr. Nader Sheibani Karkhaneh (University of Wisconsin–Madison). Germ-free (gnotobiotic) mice were derived and maintained at the UW Gnotobiotic Shared Resource. Age- (8-16 weeks old) and sex-matched mice were randomly assigned to experimental groups. All mice were housed under a standard 12-h light/12-h dark cycle with *ad libitum* access to food (Teklad Irradiated Global 16% Protein Rodent Diet, #2916, or Teklad Global 19% Protein Extruded Rodent Diet, #2919, Inotive) and water. Specific details regarding sample size, sex, and genotype for individual experiments are specified in the respective figure legends.

#### Experimental Colitis in Mice

To induce acute colitis, mice were administered 2% (w/v) dextran sulfate sodium (DSS, Thermo Fisher Scientific, #J63606.22) *ad libitum* in drinking water for 7 days, DSS-solutions were prepared and replaced twice weekly. Body weights were monitored daily from the initiation of DSS treatment to assess clinical disease severity. At the indicated time points, mice were euthanized. Colons were removed, measured for length, and flushed with PBS to remove fecal content. For histological analysis, colonic tissues (Swiss-rolls) were fixed in formalin for 24h and embedded in paraffin. Tissue processing and hematoxylin and eosin (H&E) staining were performed by the UWVC Histology Laboratory at the University of Wisconsin–Madison.

#### Arginine (Arg) treatments

For oral gavage, Arg (Sigma-Aldrich, #W381918) was dissolved in sterile PBS, and the solution was adjusted to pH 7.4. Mice received Arg daily at doses of 1.5 or 3.0 mg/g body weight. Vehicle control mice were administered an equal volume of sterile PBS. Oral gavage was initiated 2 weeks prior to DSS administration and continued daily throughout the duration of the experiment.

For *ad libitum* administration, Arg was dissolved in sterile drinking water at a concentration of 1.5% (w/v), adjusted with HCl to match the pH of standard drinking water, and filter-sterilized through a 0.22 µm membrane filter. The Arg solution was refreshed twice weekly.

#### Antibiotics (ABX) treatments

Gut microbiota depletion was achieved by administering a broad-spectrum antibiotic cocktail (AVNM) to mice via drinking water. Ampicillin (1 g/L), vancomycin (0.5 g/L), neomycin (1 g/L), metronidazole (0.5 g/L), and sucrose (10 g/L) were dissolved in tap water and filter-sterilized through a 0.2 µm membrane. Mice received the antibiotic water *ad libitum* for a minimum of 1 week before *C. muricolitidis* inoculation, with fresh solutions prepared weekly.

#### N-Acetyl-L-cysteine (NAC) treatments

For *in vivo* reactive oxygen species scavenging, mice were supplied with NAC (Sigma-Aldrich, #A7250) in drinking water at 10 mg/mL. The pH of the solution was adjusted to match normal drinking water prior to *ad libitum* administration. Fresh solutions were prepared and replaced twice weekly.

### Method Details

#### Bacteria isolation and culturing

*Clostridium muricolitidis* was isolated from the ileal contents of male Jackson Laboratory mice following established protocols ^65^. Homogenized ileal suspensions in PBS were treated with 70% (v/v) ethanol for 4 h at room temperature under aerobic conditions to enrich for spores. Samples were washed with PBS, resuspended, and plated anaerobically onto BHI agar supplemented with 0.1% (w/v) sodium taurocholate. After 48 h of incubation at 37 °C in an anaerobic chamber (Coy Laboratory Products; 2%–5% H₂, 20% CO₂, balance N₂), individual colonies were purified and confirmed by Sanger sequencing. Strains were propagated anaerobically at 37 °C in BHI broth supplemented with 0.05% (w/v) L-cysteine-HCl, 5 µg/mL hemin, 1 µg/mL vitamin K, and 0.0001% (w/v) resazurin.

*Bifidobacterium* strains were selectively isolated by plating PBS-suspended ileal contents onto TOS-propionate agar supplemented with lithium-mupirocin, followed by overnight anaerobic incubation at 37 °C. Individual colonies were randomly selected and verified via qPCR. A confirmed *Bifidobacterium* colony was then inoculated into fresh BHI medium for propagation.

Wild-type *B. subtilis* 168 and Δ*speA* strains were obtained from the Bacillus Genetic Stock Center (BGSC, The Ohio State University). Wild-type and mutant strains of *E. coli* LF82 and EHEC were generously provided by Dr. Vanessa Sperandio. Wild-type and mutant *C. sporogenes* strains were generously provided by Dr. Chun-Jun Guo ^42^.

#### Isolation of Splenocytes and Intestinal Lamina Propria Cells

Spleens were harvested, placed in cold PBS, and mechanically dissociated using a syringe plunger to generate a single-cell suspension. Suspensions were passed through a 40 µm cell strainer, centrifuged at 2,000 rpm for 5 min at 4 °C, and incubated in 1× red blood cell lysis buffer to lyse erythrocytes. Following lysis, the cells were washed with PBS and resuspended for downstream processing.

Colons and ilea (with Peyer’s patches removed) were harvested, opened longitudinally, cleared of mucus and fecal contents, and placed in cold complete RPMI (RPMI 1640 supplemented with 10% heat-inactivated FBS, 1 mM sodium pyruvate, 100 U/mL penicillin–streptomycin, 1× non-essential amino acids, and 1× GlutaMAX). Tissues were vortexed and then incubated in dissociation buffer - Ca²⁺/Mg²⁺-free Hank’s balanced salt solution (HBSS) containing 5 mM ethylenediaminetetraacetic acid (EDTA) and 1 mM dithiothreitol (DTT) - with shaking at 37 °C for 45 min to strip the epithelium. The remaining tissue fragments were digested in HBSS supplemented with 5% FBS, 1 U/mL dispase, 0.5 mg/mL collagenase type VIII, and 20 µg/mL DNase I with shaking at 37 °C for 45 min (colon) or 35 min (ileum). The digested suspension was passed through a 40 µm cell strainer and centrifuged at 2,000 rpm for 10 min at 4 °C. Lamina propria cells were enriched using a 40%/80% discontinuous Percoll gradient by centrifugation for 20 min at 4 °C without brake. Cells at the 40%/80% interface were collected and washed with cold PBS.

#### Flow Cytometry

For the T cell profiling, cells were stimulated for 4 h at 37 °C in complete RPMI containing cell stimulation cocktail (eBioscience, #00-4970-93) and GolgiPlug (BD Biosciences, #555029). Cells were washed with PBS, stained with LIVE/DEAD Fixable Aqua Viability Dye (Invitrogen, #L34966), and incubated with anti-mouse CD16/32 (TruStain FcX, BioLegend, #101320) to block Fc receptors. Surface staining was performed using fluorophore-conjugated anti-mouse antibodies against CD3 (FITC, eBioscience, #11-0032-82), CD4 (BV786, eBioscience, #417-0042-82), and CD8 (eFluor 450, eBioscience, #48-0081-82). Cells were fixed and permeabilized overnight at 4 °C using the Foxp3/Transcription Factor Staining Buffer Set (eBioscience, #00-5523-00), followed by intracellular staining for IL-17A (BV650, Thermo Fisher Scientific, #416-7177-82), Rorγt (PE, Thermo Fisher Scientific, #12-6981-82), and Foxp3 (Alexa Fluor 647, Thermo Fisher Scientific, #MA5-18160) at 4 °C. Representative gating strategies are outlined in Figure S6A.

For the myeloid cell profiling, cells were stained with LIVE/DEAD Fixable Aqua Viability Dye, Fc-blocked with anti-mouse CD16/32, and stained for surface markers using antibodies against Ly6G (APC, BioLegend, #127614), Ly6C (PE, BioLegend, #128007), MHC-II (NovaFluor Red 710, Thermo Fisher Scientific, #M024T02R04-A), CD11c (BV605, BioLegend, #117334), F4/80 (BV785, BioLegend, #123141), CD11b (V450, BD Biosciences, #560455), and CD64 (FITC, BioLegend, #139315). Representative gating strategies are outlined in Figure S11G. All data were acquired on an Attune NxT Flow Cytometer (Thermo Fisher Scientific) and analyzed using FlowJo software (v10.6.1).

#### *In Vivo* Cell Depletion

For CD4^+^ T cells depletion, mice received an initial intraperitoneal (*i.p.*) injection of anti-mouse CD4 antibody (400 μg/mouse; clone GK1.5, BioXcell, #BE0003-1) on day 1, followed by 100 μg/mouse every three days throughout the experiment. Peripheral blood samples were collected to confirm depletion efficiency by flow cytometry (Figure S6B).

For monocyte/macrophages depletion, mice were injected *i.p.* with clodronate liposomes (50 μL/mouse; Encapsula Nano Sciences, #CLD-8909) every other day throughout the experiment. Splenocytes were harvested to verify depletion efficiency by flow cytometry (Figure S10E).

#### Th17 Differentiation Assay

Splenocytes were isolated, depleted of erythrocytes using RBC lysis buffer, and resuspended in isolation buffer (PBS, 2 mM EDTA, 2% FBS). Naive CD4⁺ T cells were purified by negative selection using the Dynabeads Untouched Mouse CD4 Cells Kit (Thermo Fisher Scientific, #11416D). Purified cells were resuspended in complete RPMI-1640 medium (supplemented with 10% FBS, 1 mM sodium pyruvate, 1× MEM non-essential amino acids, 1× GlutaMAX, 50 U/mL penicillin–streptomycin) and seeded into 96-well plates pre-coated with anti-CD3 antibody (BD Biosciences, #BDB553057). Cells were treated with indicated concentration of Arg added or control media under Th17 polarizing conditions containing anti-CD28 (5 µg/mL, #BDB553295), IL-6 (10 ng/mL, #575704-BL), IL-23 (20 ng/mL, #14-8231-63), IL-1β (10 ng/mL, #211-11B-10UG), IL-1α (10 ng/mL, #211-11A-10UG), and anti-IL-4 (5 ng/mL, #14-7041-81).

Following 4 days of culture (37 °C, 5% CO₂), cells were pelleted and restimulated overnight with Cell Stimulation Cocktail. Clarified supernatants (100 µL/well) were assayed for IL-17A via mouse IL-17A ELISA (Invitrogen, #88-7371).

#### Bone Marrow-Derived Macrophages (BMDMs)

BMDMs were prepared as described previously with minor modifications ^66^. Briefly, murine bone marrow cells were cultured in DMEM supplemented with 10% FBS, 1% penicillin/streptomycin, and 20 ng/mL recombinant mouse CSF-1 (Gibco, #PMC2044). On day 7, differentiated adherent BMDMs were harvested for downstream experiments. Where indicated, cells were preincubated with specific inhibitors for 2 h prior to stimulation: 50 µM TLR2 inhibitor C29 (MedChemExpress, #HY-100461), 10 µM TLR4 inhibitor Resatorvid (MedChemExpress, #HY-11109), 5 µM cytochalasin D (Cayman Chemical, #11330), 10 µM NF-κB inhibitor BAY 11-7082 (MedChemExpress, #HY-13453), or 500 nM TGF-β inhibitor A83-01 (Thermo Fisher Scientific, #50-186-9567). For bacteria stimulation, harvested bacteria were washed twice and resuspended in PBS, followed by heat inactivation at 65 °C for 15 min. The bacterial suspension was added to BMDMs at a multiplicity of infection (MOI) of 1 or 10. BactoView Live Red (Biotium, #40101-T) was applied as manufacturer’s instructions to label bacteria. After incubation for 4 h. cells were harvested for analysis.

#### Mouse Intestinal Stem Cell Derived Spheroids

Colons were harvested, opened longitudinally, washed thoroughly with ice-cold PBS, and minced into small fragments. The tissue fragments were resuspended in 1ml digestion solution (2 mg/ml collagenase type I and 50 µg/ml gentamicin in washing medium: DMEM/F12 with HEPES supplemented with 10% FBS, 2 mM L-glutamine, 100 U/ml penicillin, and 0.1 mg/ml streptomycin) and incubated at 37 °C for 30-60 min, with vigorous pipetting every 5-10 min until epithelial units were separated. The resulting suspension was filtered through a 70 µm cell strainer, and crypts were collected by centrifugation at 200 x g. Isolated crypts were resuspended in Matrigel (Corning, #CB40234), added dropwise to the plate and inverted during polymerization at 37 °C. After polymerization, the Matrigel domes were overlaid with 500 µl L-WRN conditioned medium (supplemented with 10 mM nicotinamide, 1 mM N-acetylcysteine, 50 ng/mL mouse epidermal growth factor, 1x Pen/Strep, 2 mM GlutaMax, 1 mM HEPES, 1X N2 and 1X B27 supplements) as previously described ^67–68^. Recombinant Thbs1 (R&D systems, #7859-TH-050) and TGF-β receptor inhibitor A83-01 were added as indicated on Day 0, and spheroid diameter was measured on Day 3.

#### RNA/DNA Isolation and qPCR

Bacterial genomic DNA was extracted using the ZymoBIOMICS 96 MagBead DNA kit (Zymo Research, #D4302) following the manufacturer’s protocol. For tissue RNA extraction, samples were homogenized in Lysing Matrix A tubes (MP Biomedicals, #116910100) prior to isolation with the Aurum Total RNA Mini Kit (Bio-Rad, #7326820). Reverse transcription was performed using the LunaScript RT SuperMix Kit (New England Biolabs, #E3010L), followed by quantitative PCR using PowerUp SYBR Green Master Mix (Thermo Fisher Scientific, #A25742) on a CFX Connect Real-Time PCR system (Bio-Rad). Host transcripts were normalized to *Actb*, while bacterial targets were normalized using universal bacterial 16S rRNA gene primers. All primer sequences are provided in Table S2.

#### Whole Genome Sequencing of *C. muricolitidis*

Whole-genome sequencing was performed by GENEWIZ NGS Services from Azenta Life Sciences (South Plainfield, NJ, USA) using their Short-Read Non-Human Whole Genome Sequencing service. Extracted genomic DNA was quantified using the Qubit 3.0 Fluorometer (Thermo Fisher Scientific). Sequencing libraries were prepared with the NEBNext Ultra II DNA Library Prep Kit for Illumina following the manufacturer’s recommendations. Briefly, genomic DNA was fragmented by acoustic shearing on a Covaris S220 instrument, and fragmented DNA was cleaned and end-repaired. Adapters were ligated following 3′-end adenylations, and libraries were enriched by limited-cycle PCR. Libraries were quantified by Qubit 3.0 Fluorometer and by real-time PCR (Applied Biosystems, Carlsbad, CA, USA).

Libraries were multiplexed, clustered onto a flowcell, and sequenced on an Illumina NovaSeq instrument in a 2 × 150 bp paired-end configurations. Image analysis and base calling were performed with NovaSeq Control Software (NCS). Raw .bcl files were converted to fastq and demultiplexed with Illumina bcl2fastq v2.20, allowing one mismatch for index identification.

Reads were quality- and adapter-trimmed with Trimmomatic v0.32 and assembled de novo with SPAdes v3.10, retaining contigs ≥1,000 bp. Assembly statistics were generated with QUAST. Open reading frames were predicted with the EMBOSS tools getorf, and the resulting protein sequences were annotated with Diamond BLASTp. The assembly was additionally annotated with Prokka. Average nucleotide identity (ANI) between the isolate and the closest available reference genomes was calculated with fastANI v1.34. Digital DNA–DNA hybridization (dDDH) values were calculated using the Genome-to-Genome Distance Calculator 3.0 (https://ggdc.dsmz.de/ggdc.php).

### RNA sequencing

RNA sequencing was carried out by GENEWIZ NGS Services from Azenta Life Sciences (South Plainfield, NJ, USA). Total RNA was isolated with the RNeasy Plus Universal Mini Kit (Qiagen, Hilden, Germany) as directed by the manufacturer. RNA concentration was determined on a Qubit 3.0 Fluorometer (Thermo Fisher Scientific, Waltham, MA, USA), and RNA integrity was assessed on a 4200 TapeStation (Agilent Technologies, Santa Clara, CA, USA). Libraries were constructed with the NEBNext Ultra II RNA Library Prep Kit for Illumina (New England Biolabs, Ipswich, MA, USA). Poly(A)-containing transcripts were captured on oligo(dT) beads, heat-fragmented at 94 °C for 15 min, and reverse transcribed into first- and second-strand cDNA. Following end repair and 3′-adenylation, universal adapters were ligated and the products carried through index incorporation and limited-cycle amplification. Finished libraries were checked on the Agilent TapeStation and quantified by both Qubit 3.0 Fluorometer (Invitrogen, Carlsbad, CA, USA) and qPCR (KAPA Biosystems, Wilmington, MA, USA).

Pooled libraries were clustered on a flow cell and sequenced on an Illumina NovaSeq platform (2 × 150 bp, paired-end). NovaSeq Control Software (NCS) handled image analysis and base calling, and the resulting .bcl files were converted to fastq and demultiplexed with bcl2fastq v2.20. Following an initial quality assessment, adapter sequences and low-quality bases were removed with Trimmomatic v0.36. Filtered reads were aligned to the reference genome using STAR v2.5.2b. Gene-level counts were obtained from the resulting BAM files with featureCounts (Subread package v1.5.2), restricting quantification to uniquely mapped reads falling within annotated exons. Count matrices were analyzed in DESeq2. Pairwise contrasts between experimental groups were evaluated by the Wald test, and transcripts with an adjusted *p* < 0.05 and |log₂ fold change| > 1 were considered differentially expressed. Gene ontology analysis among differentially expressed genes were identified with GeneSCF.

### 16S rRNA Gene Amplicon Sequencing

Samples were lysed by bead beating in MagMAX Microbiome bead-beating tubes, and DNA was purified using the DNeasy 96 PowerSoil Pro QIAcube HT Kit (Qiagen, #47021). Extracted DNA was then quantified with Qubit dsDNA assay (Thermo Fisher Scientific). Amplicon library preparation and sequencing were performed by SeqCoast Genomics (Portsmouth, NH, USA). Amplicon libraries targeting the V3-V4 hypervariable region were generated with the Quick-16S Plus NGS Library Prep Kit (Zymo Research, Irvine, CA, USA), which incorporates unique dual indices. Amplification employed the degenerate forward primer 341F (CCTACGGGDGGCWGCAG, CCTAYGGGGYGCWGCAG) paired with reverse primer 806R (GACTACNVGGGTMTCTAATCC). Cycling consisted of an initial denaturation at 95 °C for 10 min; 35 cycles of 95 °C for 30 s, 55 °C for 30 s, and 72 °C for 3 min; and a terminal extension at 72 °C for 6 min. Indexed libraries were pooled and sequenced on an Illumina NextSeq 2000 using a 600-cycle flow cell kit (2 × 300 bp, paired-end). Demultiplexing, adapter and quality trimming, and run-level quality metrics were generated on-instrument with DRAGEN v4.2.7; per-sample read quality was additionally reviewed using FastQC.

Demultiplexed paired-end reads were imported and analyzed in QIIME 2 (v2021.11). Briefly, sequences were quality-filtered, denoised, merged, and screened for chimeras with DADA2, yielding a table of amplicon sequence variants (ASVs). Taxonomic assignments were obtained with a pre-trained classifier built on the SILVA reference database (release 138). Feature tables were exported from QIIME 2 and relative abundances at the phylum and genus levels were plotted as stacked bar charts in R (v4.1.2) using ggplot2. Differentially abundant taxa distinguishing the experimental groups were identified by linear discriminant analysis effect size (LEfSe) on the Galaxy implementation (http://huttenhower.sph.harvard.edu/galaxy/).

### Immunofluorescence and Fluorescence in Situ Hybridization (FISH)

For immunofluorescence, paraffin-embedded colon sections were deparaffinized in xylene, rehydrated through a graded ethanol series, and subjected to heat-induced epitope retrieval in 0.01 M sodium citrate buffer (Vector Laboratories, #H3300). Sections were blocked with 5% normal goat serum in PBST and incubated overnight at 4 °C with primary antibodies against Thbs1 (Invitrogen, #14-9756-80), CD68 (Cell Signaling Technology, #97778), or Alexa Fluor 488–conjugated E-cadherin (Cell Signaling Technology, #3199). After PBST washes, sections were incubated with corresponding secondary antibodies (Alexa Fluor 647 goat anti-mouse, #A-21240; Alexa Fluor 488 goat anti-rabbit, #A-11008; Invitrogen). Tissues were mounted and counterstained using ProLong Glass Antifade Mountant with NucBlue (Invitrogen, #P36941). Secondary antibody-only and unstained controls were included to evaluate non-specific binding and autofluorescence. Human colon sections (#CO245b; TissueArray.Com LLC, Derwood) were purchased commercially.

For FISH, deparaffinized and rehydrated sections were processed using a commercial FISH-kit (RiboTechnologies) according to the manufacturer’s protocol. Briefly, sections were hybridized with a Cy3-labeled *Clostridium* probe (5′-TTATGCGGTATTAATCTYCCTTT-3′) and a Cy5-labeled universal eubacterial probe (RiboTechnologies), followed by post-hybridization stringency washes. All fluorescence images were acquired on a Nikon A1R+ confocal laser scanning microscope.

### Prevalence of *speA* among human gut microbiome and the Crohn’s disease mucosal isolates

To evaluate the taxonomic distribution and prevalence of *speA* across human gut prokaryotes, we retrieved complete protein sequences from the Unified Human Gastrointestinal Protein (UHGP-100) catalogue (v2.0.2) ^55^. We identified *speA* by screening explicit UHGP-100 functional identifiers for “arginine decarboxylase”, then mapped matching entries back to their non-redundant representative genomes and corresponding taxonomic classifications. Finally, we counted all *speA*-harboring genomes and aggregated them across major bacterial phyla to determine prevalence within the human gut microbiome. For the mucosal Crohn’s isolates, whole genome sequences were obtained from the Devkota Lab where these species were originally isolated. Functional gene features were predicted and annotated using Prokka, and *speA* was identified among these annotations using the similar screening method.

### Meta-analysis of Arg metabolism gene expression

Analyses were carried out in R (v4.5.1). Raw counts from each study were rescaled by the trimmed mean of M-values procedure as implemented in edgeR (calcNormFactors()), and expression values were then placed on a log2 counts-per-million scale using cpm() with a prior count of 1. At the gene level, the difference between IBD and healthy control samples within each dataset was summarized as a standardized mean difference (Hedges’ g) together with its sampling variance, computed with the escalc() function of the metafor package. The resulting study-specific effect sizes were then combined across datasets under a random-effects model fitted by restricted maximum likelihood (REML) using rma() in metafor.

### Single-cell RNA-seq analysis of THBS1 expression

Publicly available single-cell RNA-seq data from patients with Crohn’s disease and healthy controls were obtained from the Broad Institute Single Cell Portal (accession SCP1884) ^69^. Raw count matrices and corresponding cell metadata were imported and processed using Scanpy (v1.11.5). Only colonic immune cells annotated as originating from the lamina propria were included in the analysis (100,072 cells). THBS1 expression was extracted for individual cells and averaged at the donor level, 12 healthy controls and 14 patients with CD were included for analysis. For cell-type-specific visualization, mean log-normalized THBS1 expression and the percentage of THBS1-expressing cells were calculated for each annotated immune cell population and disease group.

### Comparison of *speA* abundance between healthy and IBD patients

We downloaded a total of 3,110 publicly available shotgun metagenomic samples from the NCBI Sequence Read Archive (SRA), encompassing the Human Microbiome Project (HMP; n = 1,793) ^70^ and the Integrative Human Microbiome Project (HMP2/iHMP; n = 1,317) ^71^. To remove host contamination, we aligned raw reads to the human reference genome (T2T-CHM13v2.0) ^72^ using Bowtie2 (v2.5.2) ^73^ and discarded all concordantly mapped reads. We then functionally profiled the remaining non-host reads with HUMAnN4 (v4.0.0.alpha.1) to quantify gene family abundances in copies per million (CPM), and regroup them into Enzyme Commission (EC) categories. Finally, we extracted *speA* (EC: 4.1.1.19) relative abundances across all samples and compared healthy controls against IBD cohorts using the Kruskal-Wallis test followed by the post-hoc Dunn’s test with P-value adjusted for multiple comparison using Holm’s method.

### Quantification and Statistical Analysis

Data are presented as mean ± SEM, with individual symbols representing individual biological samples. Sample sizes, number of independent replicates, and specific statistical tests are detailed in the corresponding figure legends. Data normality was assessed prior to statistical testing. For two-group comparisons, an unpaired Welch’s t-tests or a non-parametric Mann–Whitney *U* test was performed, as appropriate. Multi-group comparison was performed using one-way ANOVA with Tukey’s post-hoc test, or two-way ANOVA with Sidak post-hoc test for two-factor designs. All statistical analyses were conducted using GraphPad Prism 8 (GraphPad Software, San Diego, CA, USA). Statistical significance was defined as *p* < 0.05, designated as follows: * *p* < 0.05, *p* < 0.01, *** *p* < 0.001, **** *p* < 0.0001, and ns (not significant).

## Declaration of generative AI and AI-assisted technologies in the manuscript preparation process

During the preparation of this work, the authors used ChatGPT 5.5 (OpenAI) for language polishing and grammar checking. The authors reviewed and edited the content as needed and take full responsibility for the content of the published article.

## Acknowledgements

We gratefully acknowledge the Flow Cytometry Laboratory of the University of Wisconsin Carbone Cancer Center (supported in part by NIH/NCI grant P30 CA014520) for facility access and technical support. We thank Dr. Jenny Gumperz for providing access to additional flow cytometry instrumentation. We thank Dr. Bo Liu, Dr. Ting Zhou and Dr. Nader Sheibani Karkhaneh for generously providing *LysM-Cre*;*Thbs1^fl/fl^* and *Thbs1^-/-^* mice. Wild-type and knockout strains of *C. sporogenes* were generously supplied by Dr. Chun-Jun Guo. Schematic illustrations were created using BioRender.com. M.A. is supported by the Shaw Early Research Career Award (Greater Milwaukee Foundation), NIH grant R00AI159227, the Vilas Life Cycle Professorship, the Wisconsin Alumni Research Foundation (WARF) the University of Wisconsin (UW)–Madison Office of the Vice Chancellor for Research (OVCR), and UW–Madison MMI start-up funding. C.Y. is supported by the Wisconsin Partnership Program Postdoctoral Grant Program award.

## Contributions

Conceptualization: CY, MA

Data curation: CY, WD, ZJS

Formal analysis: CY, WD, ZJS

Funding acquisition: CY, MA

Investigation: CY, WD, BKM, GH, KS, KJS

Methodology: CY, WD, ZJS, BKM

Project administration: MA

Resources: MA, PB, SD, VS

Software: WD, ZJS

Supervision: MA

Visualization: CY, WD, ZJS

Writing - original draft: CY

Writing - review & editing: MA, CY, WD, BKM, GH, KS, KJS, ZJS, PB, SD, VS

## Notes

### Competing Interest Statement

The authors have declared no competing interest.

