## Supplemental Figure 1-12 for "Gut Commensal Pathobionts Determine Colitis Response to Dietary Arginine"

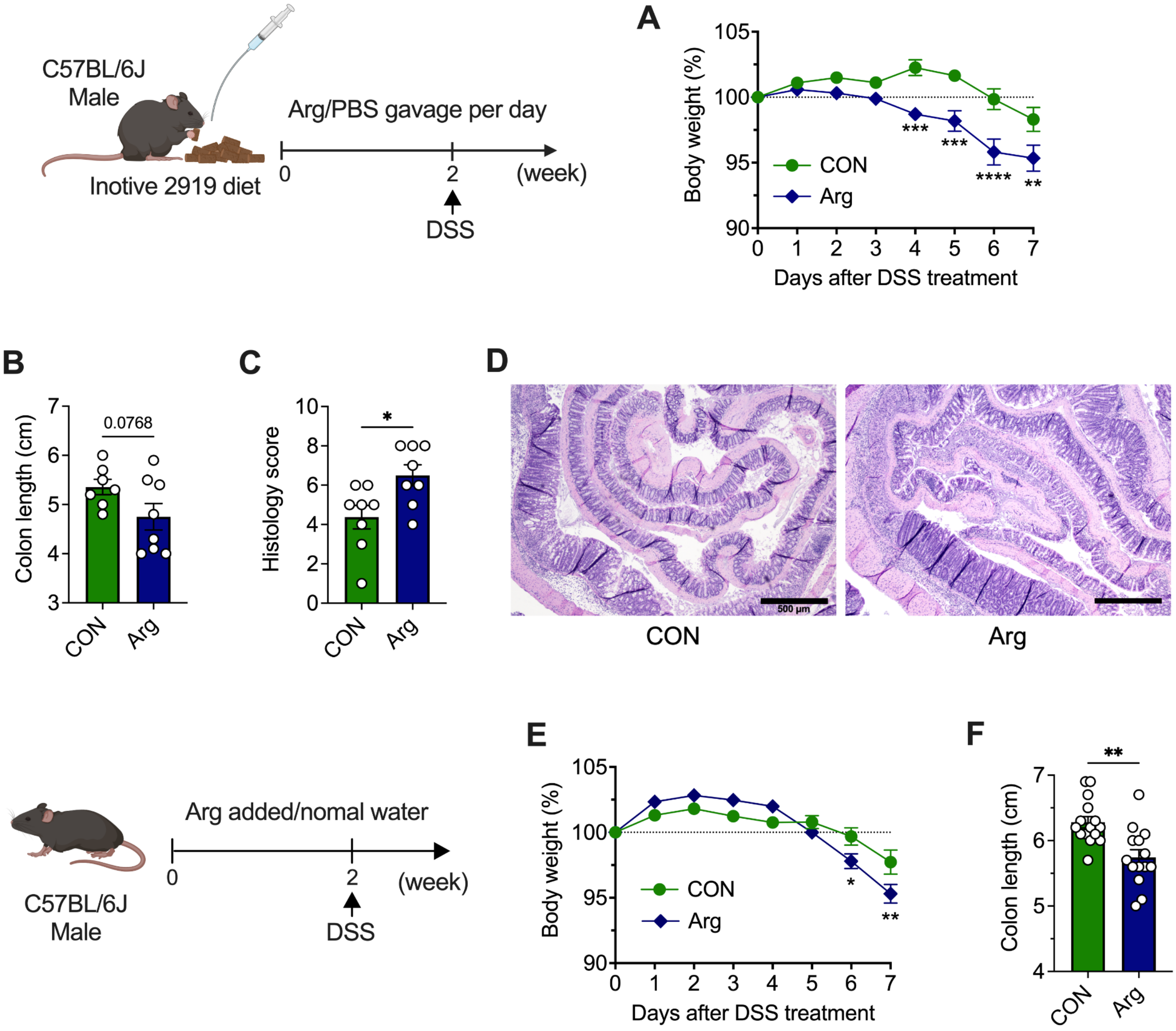



**Figure S1. Dietary Arg exacerbates colitis independently of the base diet and the method of delivery, related to Figure 1.**

(A–D) SPF C57BL/6J (Jackson) male mice maintained on Inotiv 2919 diet were gavaged daily with Arg or with PBS for 3 weeks; 2% DSS was given in the drinking water from week 2 for 7 days (n = 8/group). (A) Body weight percentage. (B) Day 7 colon lengths. (C and D) Colonic histological scores and representative H&E images (scale bar, 500 μm).

(E and F) SPF C57BL/6J (Jackson) male mice received Arg added or normal water *ad libitum* for 3 weeks, with 2% DSS given from week 2 for 7 days. (E) Body weight percentage changes. (F) Day 7 colon lengths (n = 14-16/group).

Data are mean ± SEM; each point represents an individual mouse. Statistical analyses: two-way ANOVA with Sidak test (A and E), unpaired Welch’s t-tests (B, C, and F). $*p < 0.05$; $**p < 0.01$; $***p < 0.001$; ns, not significant.

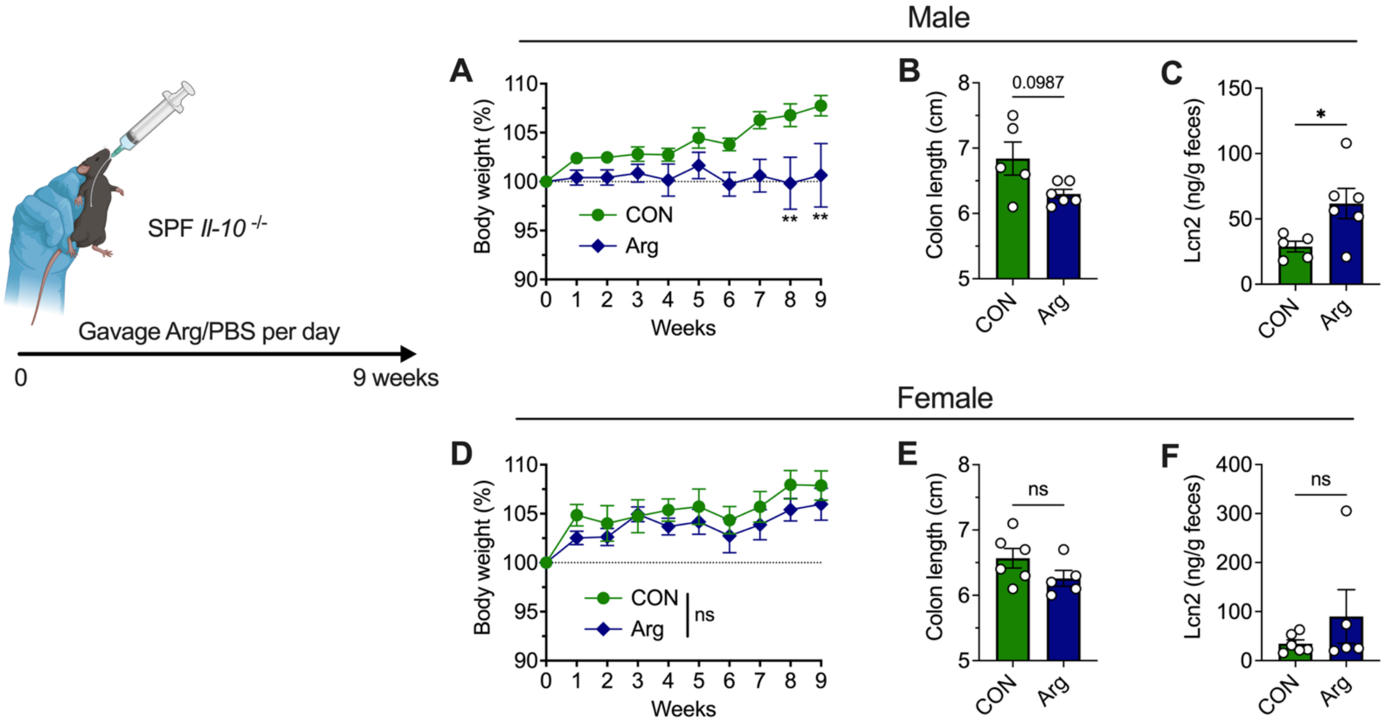


**Figure S2. Dietary Arg exacerbates spontaneous colitis in male but not female *Il-10*$^{-/-}$ mice, related to Figure 1.**

(A-F) SPF *Il10*$^{-/-}$ mice were gavaged daily with Arg or PBS for 9 weeks (n = 5-6/group). (A-C) Male mice: (A) body weight percentage changes, (B) colon length at week 9, and (C) fecal lipocalin-2 (Lcn2) at week 9. (D-F) Female mice: (D) body weight percentage changes, (E) colon length at week 9, and (F) fecal Lcn2 at week 9.

Data are mean ± SEM; each point represents an individual mouse. Statistical analyses: two-way ANOVA with Sidak test (A and D), unpaired Welch’s t-tests (B, C, E, and F). $*p < 0.05$; $**p < 0.01$; listed; ns, not significant

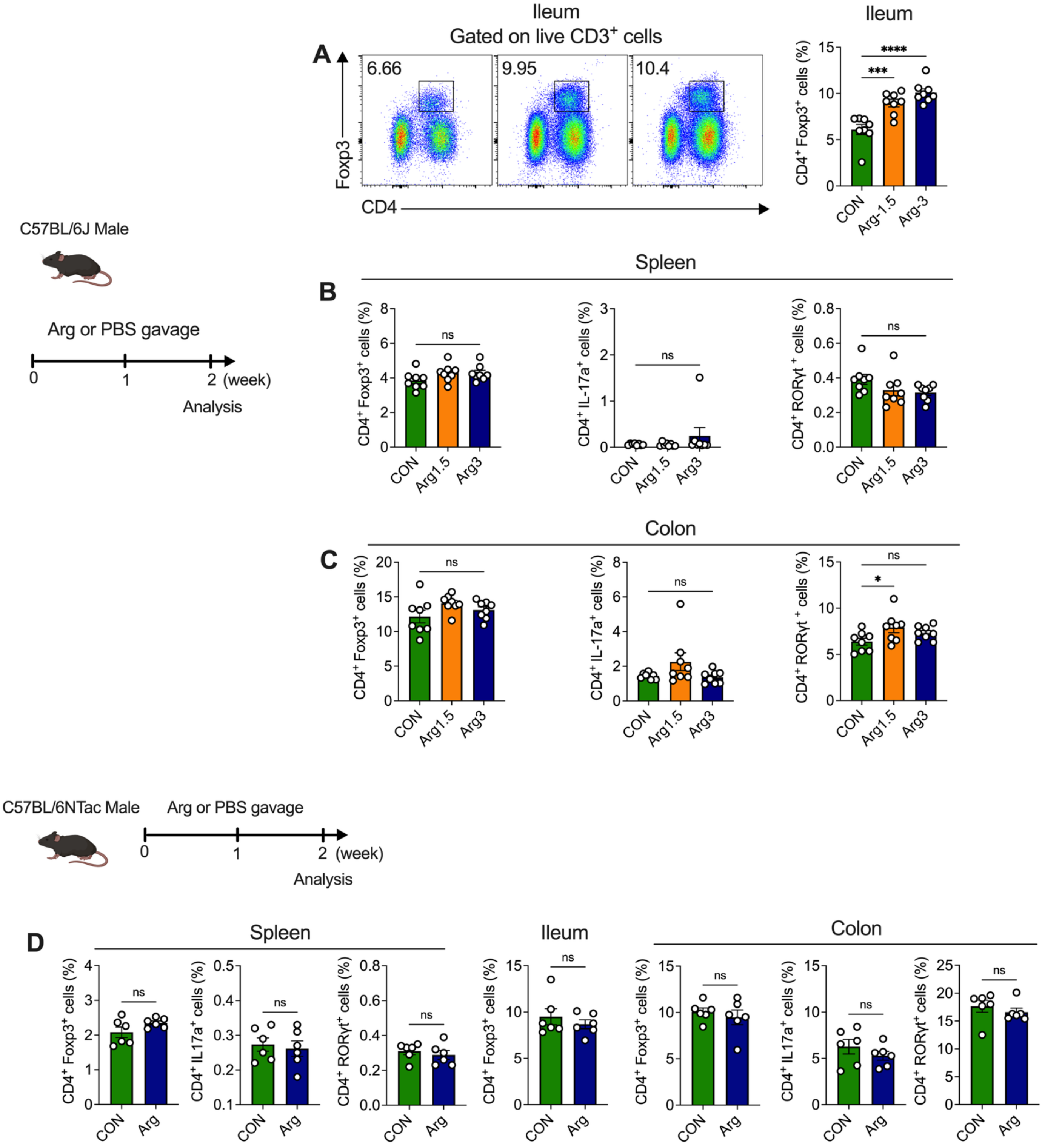



**Figure S3. Dietary Arg alters ileal T cell subsets without affecting the spleen or colon in Jackson male mice, related to Figure 2.**

(A-C) SPF C57BL/6J (Jackson) male mice were gavaged daily with Arg at 1.5 mg/g (Arg-1.5) or 3 mg/g (Arg-3) body weight, or PBS (CON), for 2 weeks in the absence of DSS challenge (n = 8/group). (A) Representative ileal flow cytometry plots and frequencies of $CD4^+$ $Foxp3^+$ cells among live $CD3^+$ cells. (B) Frequencies of splenic $CD4^+$ $Foxp3^+$, $CD4^+$ $IL\text{-}17a^+$, and $CD4^+$ $Ror\gamma t^+$ cells among live $CD3^+$ cells. (C) Frequencies of colonic $CD4^+$ $Foxp3^+$, $CD4^+$ $IL\text{-}17a^+$, and $CD4^+$ $Ror\gamma t^+$ cells among live $CD3^+$ cells.

(D) Frequencies of $CD4^+$ $Foxp3^+$, $CD4^+$ $IL\text{-}17a^+$, and $CD4^+$ $Ror\gamma t^+$ cells among live $CD3^+$ cells in the spleen, ileum, and colon of SPF C57BL/6NTac (Taconic) male mice treated daily with Arg or PBS for 2 weeks (n = 6/group).

Data are presented as mean ± SEM; each symbol represents an individual mouse. Statistical analyses: one-way ANOVA with Tukey's post hoc test (A-C) and unpaired Welch’s t-tests (D). $****p < 0.0001$, $***p < 0.001$, $**p < 0.01$, $*p < 0.05$; ns, not significant.

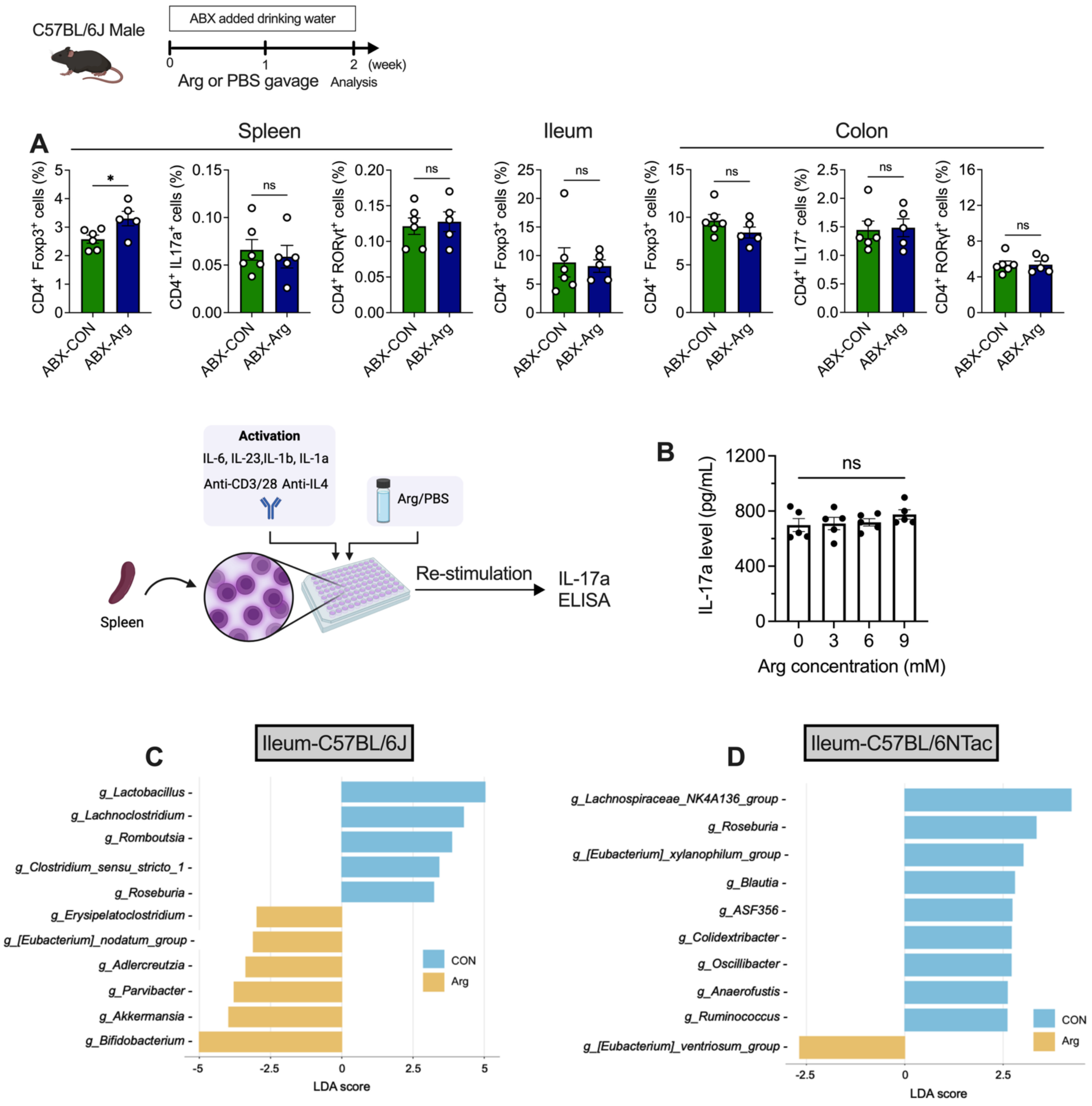


**Figure S4. The effect of dietary Arg on Th17 cells is gut microbiota dependent, related to Figure 2.**

(A) Frequencies of $CD4^+$ $Foxp3^+$, $CD4^+$ $IL\text{-}17a^+$, and $CD4^+$ $Ror\gamma t^+$ cells among live $CD3^+$ cells in the spleen and colon, and of $CD4^+$ $Foxp3^+$ cells in the ileum, of SPF C57BL/6J (Jackson) male mice administered an antibiotic cocktail (ABX) in drinking water and gavaged daily with Arg (ABX-Arg) or PBS (ABX-CON) for 2 weeks (n = 6/group).

(B) Experimental schematic and IL-17a levels measured via ELISA in supernatants of Th17 skewed cells cultured with the indicated concentrations of Arg (n = 5/group).

(C and D) Enriched ileal bacterial genera in Arg-treated compared with CON Jackson (C) and Taconic (D) male mice were identified by LEfSe.

Data are presented as mean ± SEM; each symbol represents an individual mouse. Statistical analyses: unpaired Welch’s t-tests (A) and one-way ANOVA with Tukey's post hoc test (B). $*p < 0.05$; ns, not significant.

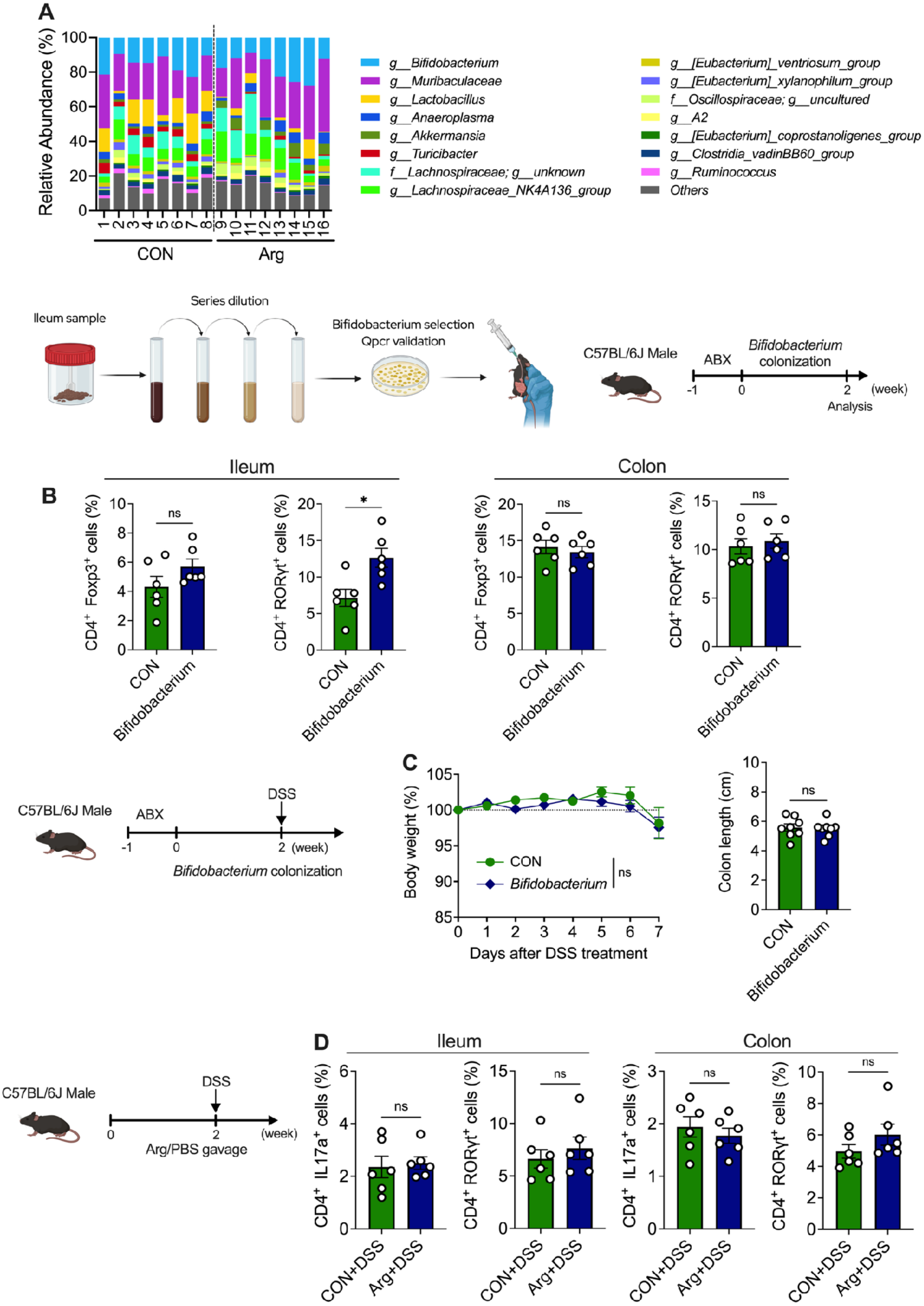

A
Relative Abundance (%)
100
80
60
40
20
0
1 2 3 4 5 6 7 8 9 10 11 12 13 14 15 16
CON
Arg
g__Bifidobacterium
g__Muribaculaceae
g__Lactobacillus
g__Anaeroplasma
g__Akkermansia
g__Turicibacter
f__Lachnospiraceae; g__unknown
g__Lachnospiraceae_NK4A136_group
g__[Eubacterium]_ventriosum_group
g__[Eubacterium]_xylanophilum_group
f__Oscillospiraceae; g__uncultured
g__A2
g__[Eubacterium]_coprostanoligenes_group
g__Clostridia_vadinBB60_group
g__Ruminococcus
Others
Ileum sample
Series dilution
Bifidobacterium selection
Qpcr validation
C57BL/6J Male
ABX
Bifidobacterium colonization
-1 0 2 (week)
Analysis
B
Ileum
$CD4^+$ $Foxp3^+$ cells (%)
0 2 4 6 8 10
ns
CON
Bifidobacterium
$CD4^+$ $RORγt^+$ cells (%)
0 5 10 15 20
*
CON
Bifidobacterium
Colon
$CD4^+$ $Foxp3^+$ cells (%)
0 5 10 15 20
ns
CON
Bifidobacterium
$CD4^+$ $RORγt^+$ cells (%)
0 5 10 15
ns
CON
Bifidobacterium
C57BL/6J Male
ABX
DSS
-1 0 2 (week)
Bifidobacterium colonization
C
Body weight (%)
85 90 95 100 105
CON
Bifidobacterium
ns
0 1 2 3 4 5 6 7
Days after DSS treatment
Colon length (cm)
0 2 4 6 8 10
ns
CON
Bifidobacterium
C57BL/6J Male
DSS
0 2 (week)
Arg/PBS gavage
D
Ileum
$CD4^+$ $IL17a^+$ cells (%)
0 2 4 6
ns
CON+DSS
Arg+DSS
$CD4^+$ $RORγt^+$ cells (%)
0 5 10 15
ns
CON+DSS
Arg+DSS
Colon
$CD4^+$ $IL17a^+$ cells (%)
0 1 2 3
ns
CON+DSS
Arg+DSS
$CD4^+$ $RORγt^+$ cells (%)
0 2 4 6 8 10
ns
CON+DSS
Arg+DSS

**Figure S5. *Bifidobacterium* mediates dietary Arg induced promotion of ileal Th17 cells in Jackson male mice, related to Figure 2.**

(A) Colonic microbiota composition in SPF C57BL/6J (Jackson) male mice after 2 weeks of daily oral gavage with Arg or PBS (n = 7-8/group).

(B) Experimental schematic of *Bifidobacterium* isolation from ileal content and subsequent colonization of ABX-treated Jackson male mice. Frequencies of ileal and colonic $CD4^+$ $Foxp3^+$ and $CD4^+$ $Ror\gamma t^+$ cells (gated on live $CD3^+$ cells) in *Bifidobacterium* colonized or control mice (n = 6/group).

(C) Body weight and colon length in *Bifidobacterium* colonized or control mice (n = 7-8/group).

(D) Frequencies of ileal and colonic $CD4^+$ $IL\text{-}17a^+$ and $CD4^+$ $Ror\gamma t^+$ cells (gated on live $CD3^+$ cells) in Jackson male mice gavaged daily with Arg or PBS after DSS-induced colitis (n = 6/group).

Data are presented as mean ± SEM; each symbol represents an individual mouse. Statistical analyses: unpaired Welch’s t-tests (B-D) or two-way ANOVA with Sidak post hoc test (C). $*p < 0.05$; ns, not significant.

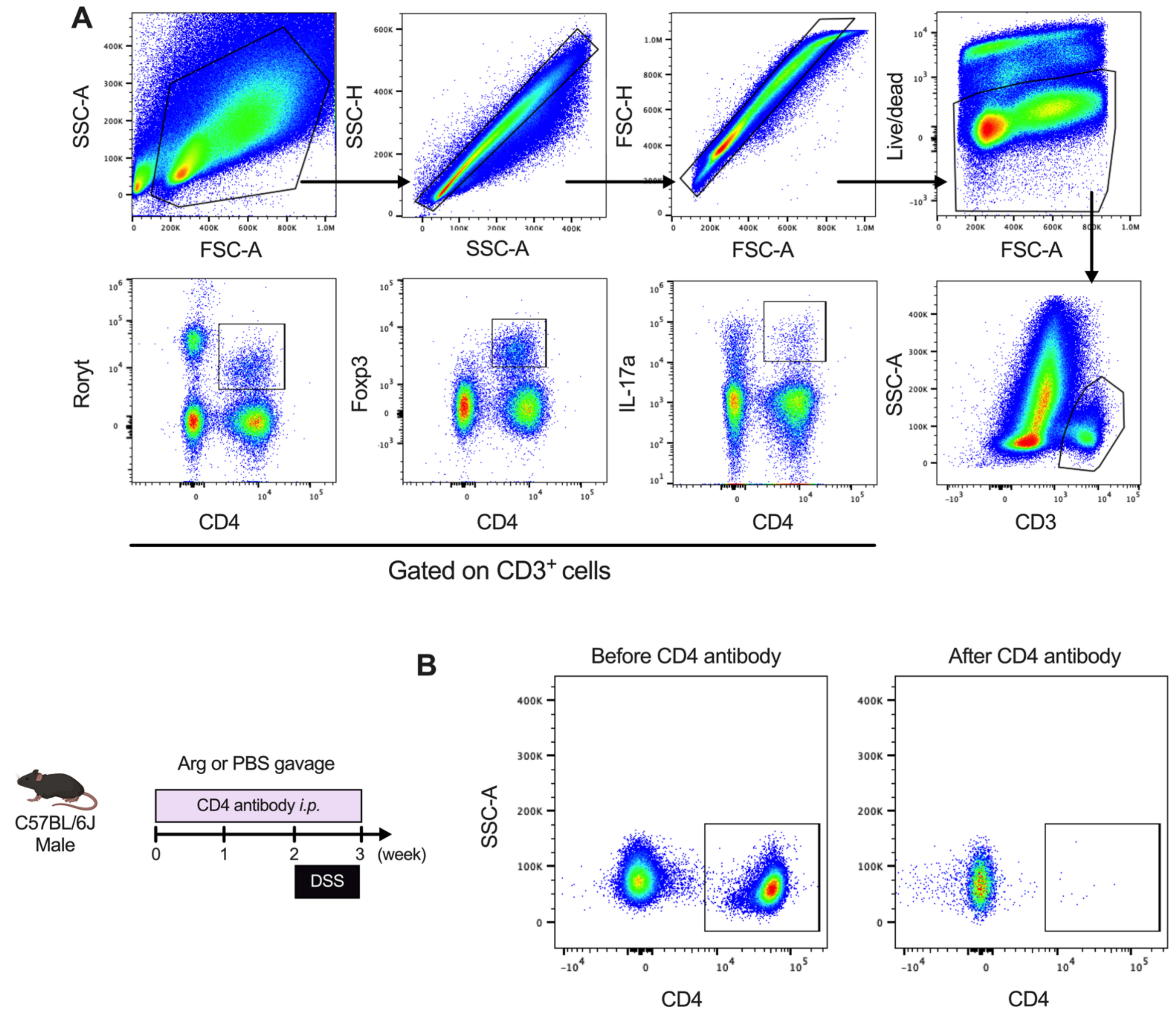



**Figure S6. Flow cytometry gating strategy and validation of $CD4^+$ cells depletion, related to Figures 2 and S3-S6.**

(A) Gating hierarchy for the identification of live $CD3^+$ $CD4^+$ T cell subsets ($Foxp3^+$, $Ror\gamma t^+$, and $IL\text{-}17A^+$) from mouse intestinal tissue and spleen.

(B) Representative flow cytometry plots of peripheral blood showing $CD4^+$ T cells before and after anti-CD4 antibody administration.

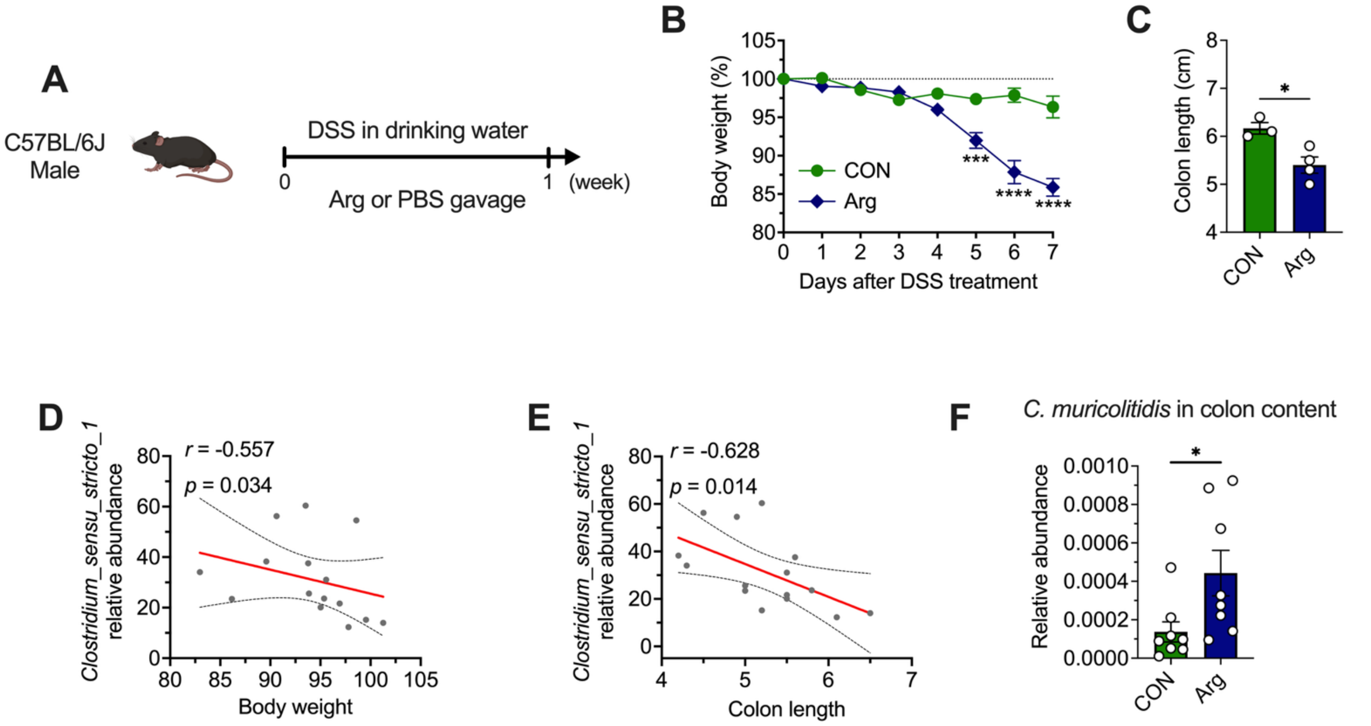


**Figure S7. Concurrent Arg administration during DSS challenge exacerbates colitis with *C. muricolitidis* expansion, related to Figure 3.**

(A-C) SPF C57BL/6J (Jackson) male mice were gavaged daily with Arg or PBS and concurrently treated with 2% DSS in drinking water for 7 days (n = 3-4/group). (A) Experimental scheme. (B) Body weight percentage changes. (C) Day 7 colon length.

(D and E) Spearman’s correlations of the relative abundance of *Clostridium sensu stricto 1* in ileal contents with body weight (D) and colon length (E).

(F) Relative abundance of *C. muricolitidis* in colon contents determined by strain-specific qPCR (n = 8/group).

Data are presented as mean ± SEM; each symbol represents an individual mouse. Statistical analyses: two-way ANOVA with Sidak post hoc test (B), unpaired Welch’s t-tests (C), two-tailed Mann-Whitney test (F), and Spearman correlation (D and E). $****p < 0.0001$, $***p < 0.001$, $*p < 0.05$.

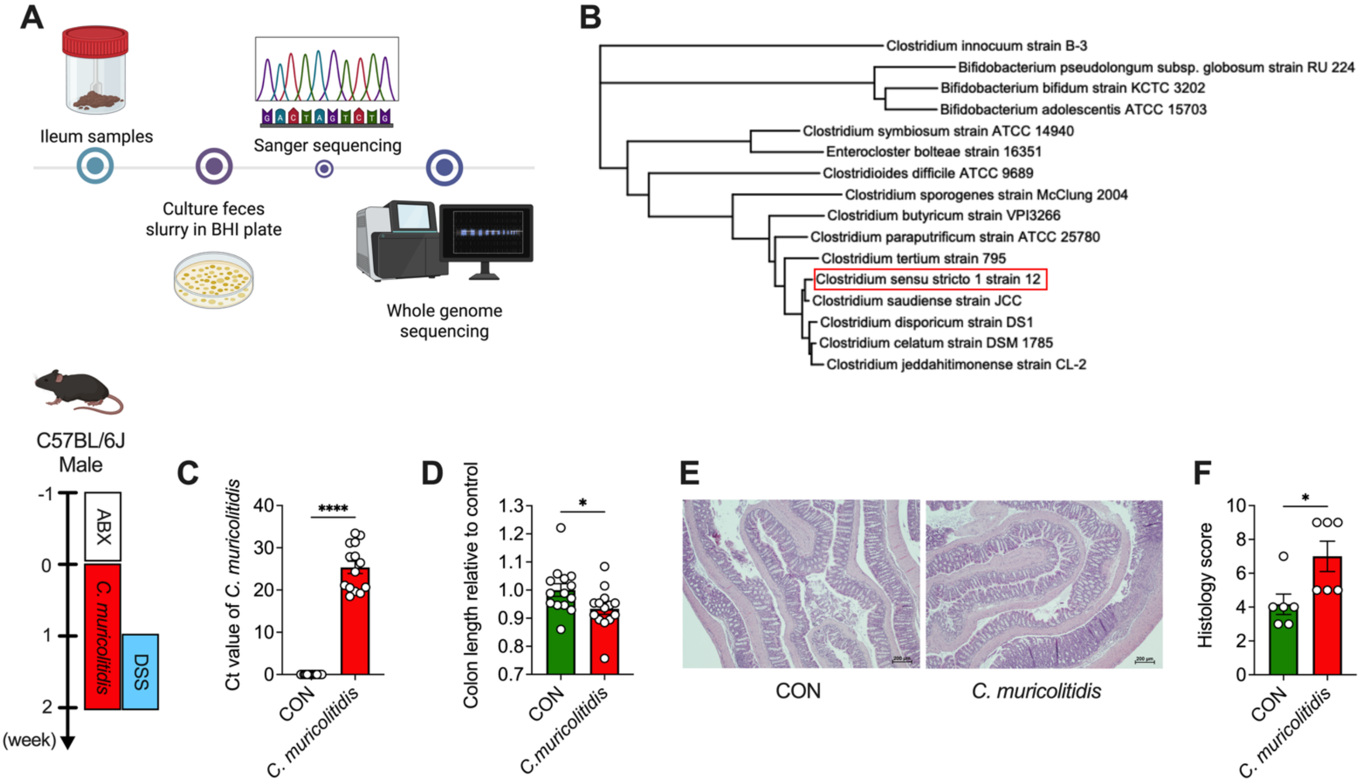


**Figure S8. Isolation, phylogenetic characterization, and colitogenicity of *C. muricolitidis* in ABX-pretreated mice, related to Figure 3.**

(A) Workflow for the isolation and identification of *C. muricolitidis* from ileal contents.

(B) Neighbor-joining phylogenetic tree based on full-length 16S rRNA gene sequences of *C. muricolitidis* (boxed).

(C–F) SPF male C57BL/6J mice were pretreated with ABX and orally gavaged with *C. muricolitidis* or control vehicle prior to and during 2% DSS exposure. (C) qPCR verification for the colonization of *C. muricolitidis*. (D) Day 7 colon length, normalized to the mean of the control group (n = 14/group). (E) Representative colonic H&E sections. Scale bars, 200 μm. (F) Histology scores (n = 6/group). Data from 2 independent experiments.

Data are presented as mean ± SEM; each symbol represents an individual mouse. Statistical analyses: two-tailed Mann-Whitney test (C) and unpaired Welch’s t-tests (D and F). ****$p < 0.0001$, *$p < 0.05$.

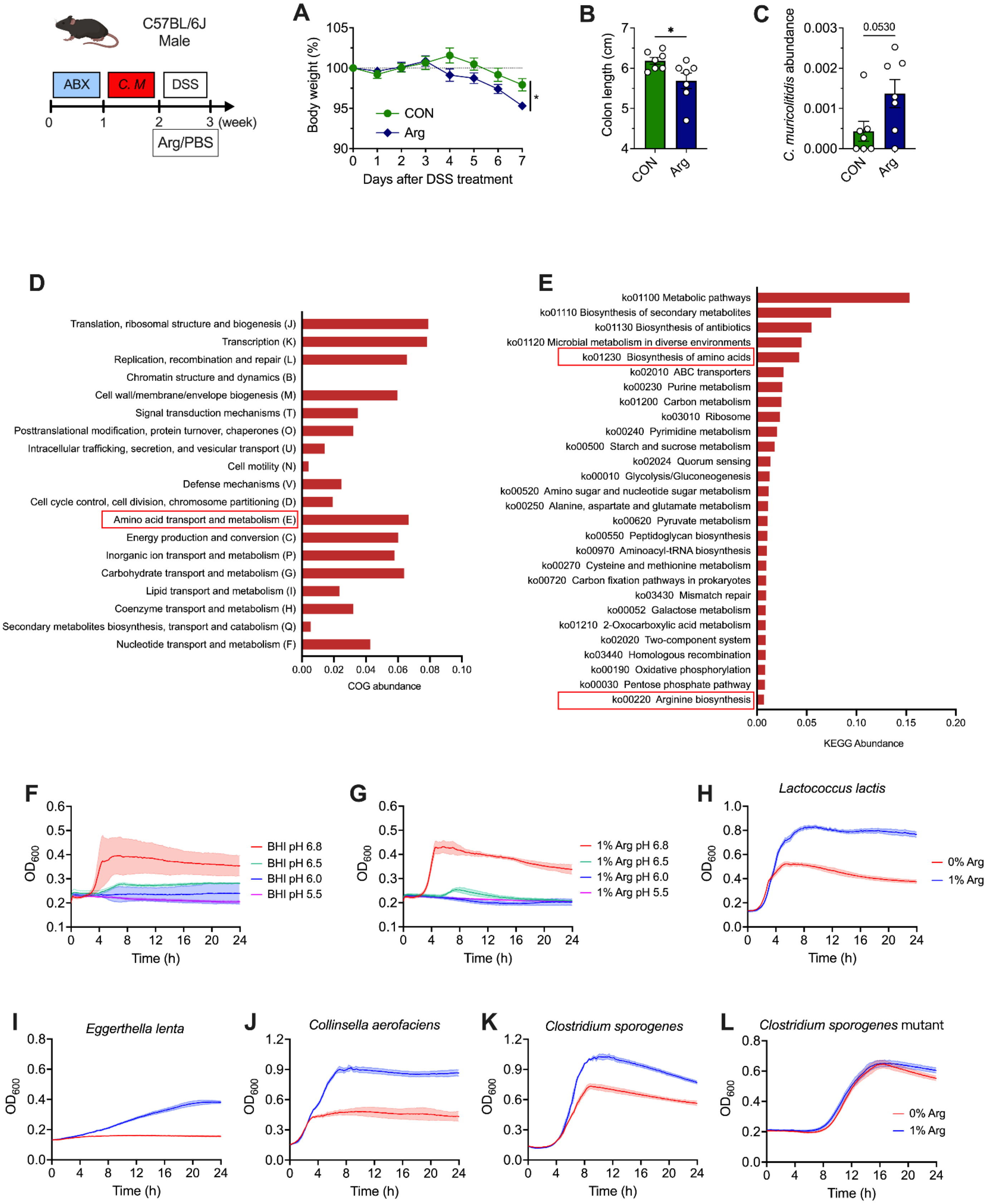


**Figure S9. Arg metabolic capacity of *C. muricolitidis* and *arcA*-dependent growth responses in gut bacteria, related to Figure 4**

(A–C) SPF C57BL/6J (Jackson) male mice were treated with ABX in drinking water for 1 week, colonized with *C. muricolitidis* for 1 week, and then gavaged daily with Arg or PBS with 2% DSS administered in drinking water for 7 days (n = 7/group). (A) Body weight percentage changes. (B) Day 7 colon length. (C) Relative abundance of *C. muricolitidis* in colon content.

(D and E) COG and KEGG functional annotation of the *C. muricolitidis* genome.

(F and G) *In vitro* growth of *C. muricolitidis* in various pH media with or without Arg.

(H–L) *In vitro* growth of (H) *Lactococcus lactis,* (I) *Eggerthella lenta,* (J) *Collinsella aerofaciens,* and (K) *Clostridium sporogenes*, and (L) *Clostridium sporogenes* Arg deiminase mutant in BHI with or without Arg.

Data are presented as mean ± SEM; each symbol represents an individual mouse. Statistical analyses: two-way ANOVA with Sidak post hoc test (A), unpaired Welch’s t-tests (B), and two-tailed Mann-Whitney test (C). $*p < 0.05$, listed.

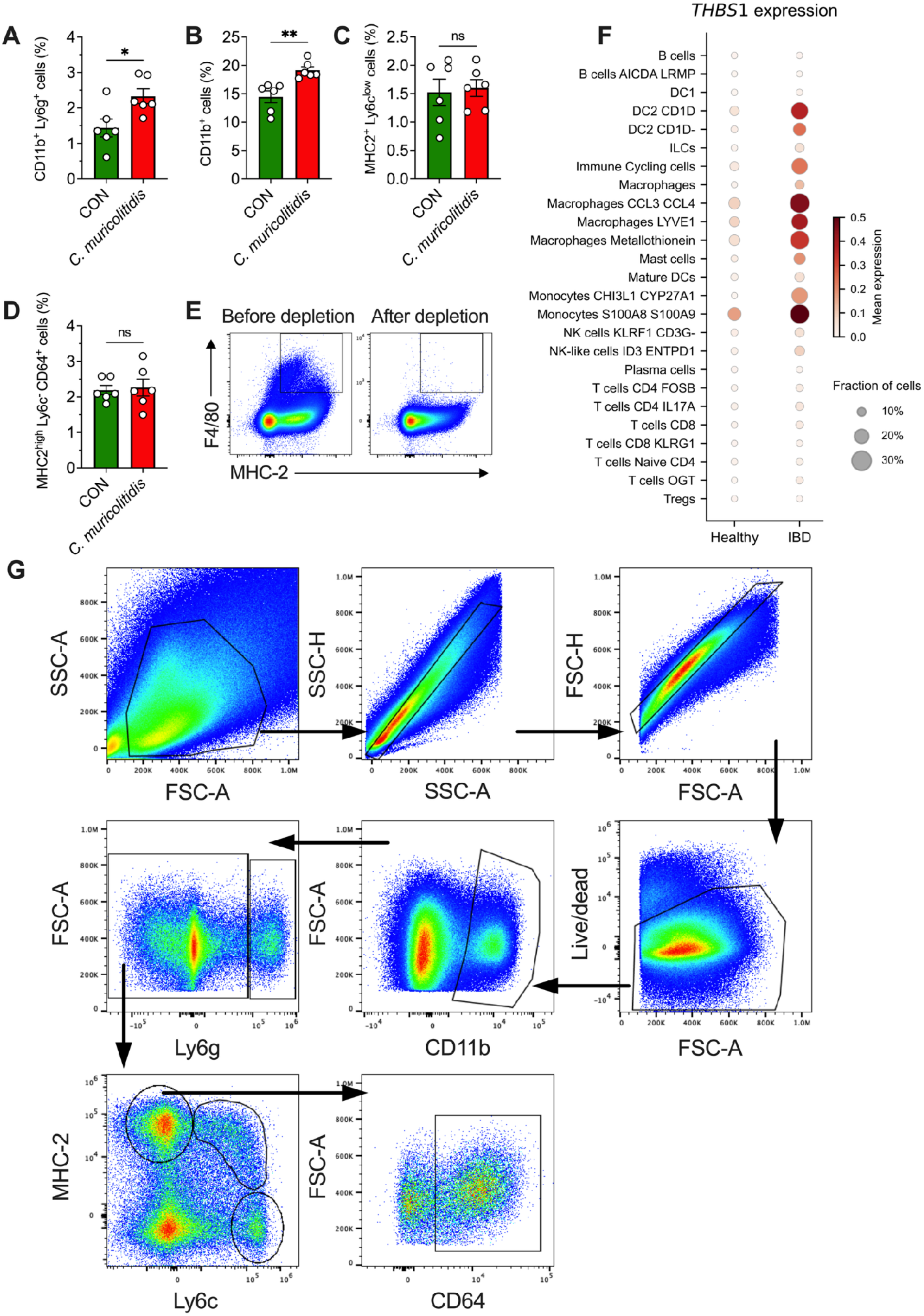


A
CD11b$^+$ Ly6g$^+$ cells (%)
4
3
2
1
0
*
CON
C. muricolitidis
B
CD11b$^+$ cells (%)
25
20
15
10
5
0
**
CON
C. muricolitidis
C
MHC2$^+$ Ly6c$^{low}$ cells (%)
2.5
2.0
1.5
1.0
0.5
0.0
ns
CON
C. muricolitidis
D
MHC2$^{high}$ Ly6c$^-$ CD64$^+$ cells (%)
4
3
2
1
0
ns
CON
C. muricolitidis
E
Before depletion
After depletion
F4/80
MHC-2
$10^4$
$10^3$
0
F
*THBS1* expression
B cells
B cells AICDA LRMP
DC1
DC2 CD1D
DC2 CD1D-
ILCs
Immune Cycling cells
Macrophages
Macrophages CCL3 CCL4
Macrophages LYVE1
Macrophages Metallothionein
Mast cells
Mature DCs
Monocytes CHI3L1 CYP27A1
Monocytes S100A8 S100A9
NK cells KLRF1 CD3G-
NK-like cells ID3 ENTPD1
Plasma cells
T cells CD4 FOSB
T cells CD4 IL17A
T cells CD8
T cells CD8 KLRG1
T cells Naive CD4
T cells OGT
Tregs
Healthy
IBD
Mean expression
0.5
0.4
0.3
0.2
0.1
0.0
Fraction of cells
10%
20%
30%
G
SSC-A
800K
600K
400K
200K
0
0 200K 400K 600K 800K 1.0M
FSC-A
SSC-H
1.0M
800K
600K
400K
200K
0
0 200K 400K 600K 800K
SSC-A
FSC-H
1.0M
800K
600K
400K
200K
0
0 200K 400K 600K 800K 1.0M
FSC-A
FSC-A
1.0M
800K
600K
400K
200K
0
$-10^5$ 0 $10^5$ $10^6$
Ly6g
FSC-A
1.0M
800K
600K
400K
200K
0
$-10^4$ 0 $10^4$ $10^5$
CD11b
Live/dead
$10^6$
$10^5$
$10^4$
0
$-10^4$
0 200K 400K 600K 800K 1.0M
FSC-A
MHC-2
$10^6$
$10^5$
$10^4$
0
0 $10^5$ $10^6$
Ly6c
FSC-A
1.0M
800K
600K
400K
200K
0
0 $10^4$ $10^5$
CD64

**Figure S10. Characterization of colonic myeloid cells, related to Figure 6**

(A-D) Frequencies of (A) $CD11b^+$ $Ly6g^+$ neutrophil cells, (B) $CD11b^+$ cells, (C) $MHC\text{-}II^+$ $Ly6C^{low}$ cells, and (D) $MHC\text{-}II^{high}$ $Ly6C^-$ $CD64^+$ cells among live mononuclear cells (n = 6/group).

(E) Representative images for macrophage depletion with clodronate.

(F) Dot plot displaying *THBS1* expression across mucosal immune cell populations, reanalyzed from the publicly available single-cell RNA-seq atlas (accession SCP1884). Dot color represents mean normalized expression levels, and dot size indicates the proportion of cells expressing *THBS1*. Cell type labels follow the original annotation of Kong et al. [69]

(G) Gating strategy for the colonic myeloid populations shown in (A–C) and in Figures 6A and 6B.

Data are presented as mean ± SEM; each symbol represents an individual mouse. Statistical analyses: unpaired Welch’s t-tests (A-D). $**p < 0.01$, $*p < 0.05$; ns, not significant.

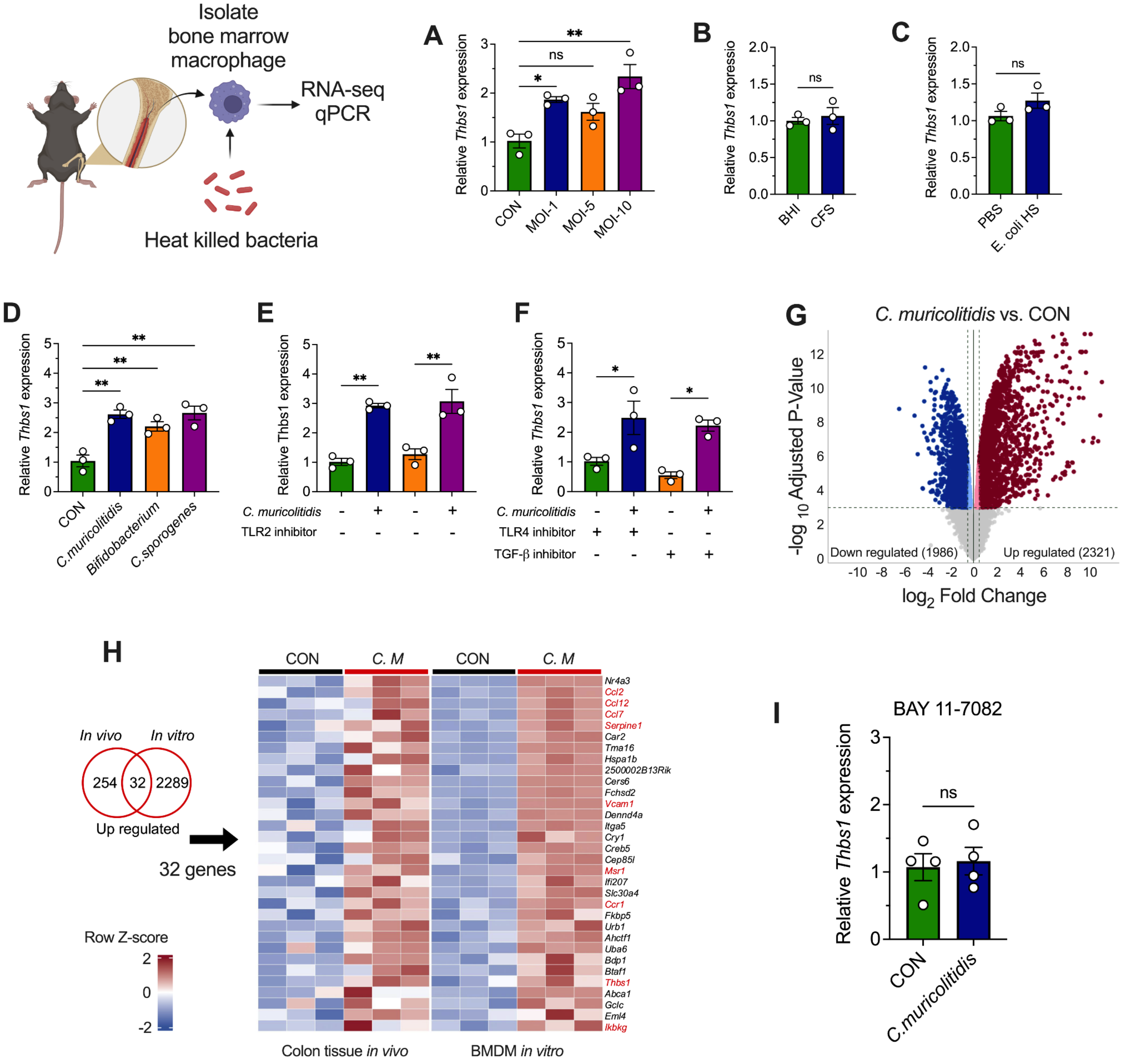


**Figure S11. Heat-killed *C. muricolitidis* induces Thbs1 in BMDMs through phagocytosis-dependent NF-κB activation, Related to Figure 6**

(A-D) Thbs1 expression in BMDMs stimulated with (A) heat-killed *C. muricolitidis*, (B) *C. muricolitidis* cell-free supernatant (CFS), and (C-D) other heat-killed bacteria (*E. coli HS, Bifidobacterium,* and *C. sporogenes*) (n = 3/group).

(E and F) Thbs1 expression in BMDMs stimulated with heat-killed *C. muricolitidis* in the presence or absence of a TLR2 inhibitor (E), or a TLR4 inhibitor or TGF-β inhibitor (F) (n = 3/group).

(G) Volcano plot of differentially expressed genes in BMDMs stimulated with heat-killed *C. muricolitidis* versus controls (CON). (n = 3/group)

(H) Venn plot of the upregulated genes in C. muricolitidis-colonized mice and C. muricolitidis-stimulated BMDMs compared with CON, and expression of the 32 shared genes across both datasets. NF-κB pathway-related genes are highlighted in red.

(I) Thbs1 expression in BMDMs stimulated with heat-killed *C. muricolitidis* in the presence of the NF-κB inhibitor BAY 11-7082 (n = 4/group).

Data are presented as mean ± SEM; each symbol represents an independent biological replicate. Statistical analyses: one-way ANOVA with Tukey's post hoc test (A, D, E, and F), unpaired Welch’s t-tests (B, C, and I). $***p < 0.001$, $**p < 0.01$, $*p < 0.05$; ns, not significant.

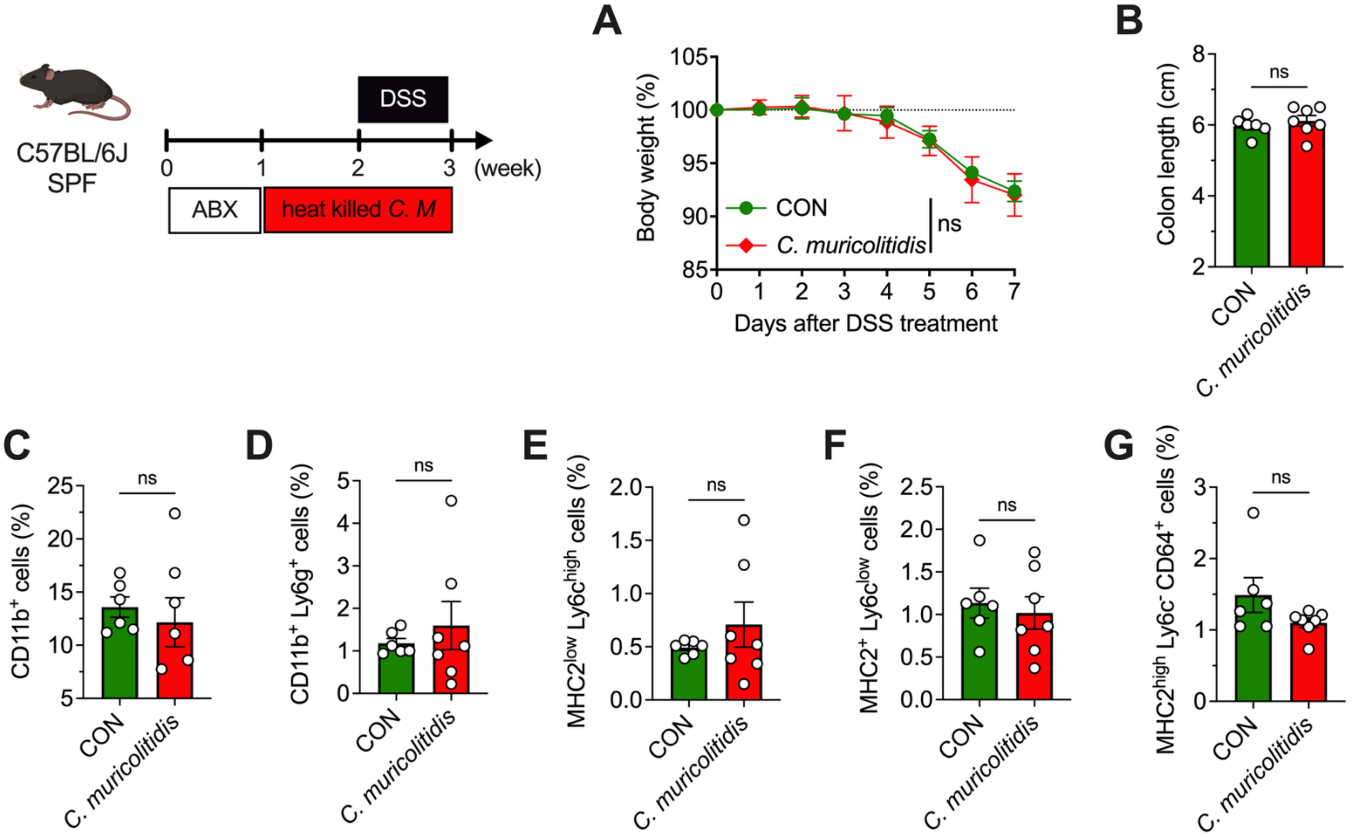


**Figure S12. Heat-killed *C. muricolitidis* fails to exacerbate colitis or recruit myeloid cells *in vivo*, Related to Figure 6**

(A-G) SPF C57BL/6J male mice were administered an antibiotic cocktail (ABX) in drinking water for 1 week, gavaged daily with heat-killed *C. muricolitidis* or vehicle (CON) for 2 weeks and given 2% DSS in drinking water for 7 days (n = 6/group). (A) Body weight changes. (B) Day 7 colon length. Frequencies of (C) $CD11b^+$ cells, (D) $CD11b^+$ $Ly6G^+$ neutrophils, (E) $MHC\text{-}II^{low}$ $Ly6C^{high}$ monocytes, (F) $MHC\text{-}II^+$ $Ly6C^{low}$ cells, and (G) $MHC\text{-}II^{high}$ $Ly6C^-$ $CD64^+$ macrophages.

Data are presented as mean ± SEM; each symbol represents an individual mouse. Statistical analyses: two-way ANOVA with Sidak post hoc test (A) and unpaired Welch’s t-tests (B-G). ns, not significant.
